# Encoded Lysines at the Beginning of Coding Sequences Increase the Output of Translation Through Both Their A-Enriched Codons and Side Chains

**DOI:** 10.64898/2026.12.29.777297

**Authors:** Claire Toffano-Nioche, Ji Wang, David Garenne, Vincent Noireaux, Jean Lehmann

## Abstract

The effect on translation of lysines encoded just after the start codon and that of adenines occurring before the start codon are investigated. It is found that expression in *E. coli* increases monotonically as the number of lysine codons increases from 0 to 3 in positions 3-5, a phenomenon which also occurs for asparagine and tyrosine. An examination of bacterial and archaeal proteomes reveals an excess of lysine from position 2 (maximum) to position 10, revealing that these cells use the effect to modulate protein output. The amplitude of this excess in lysine and arginine as a function of optimal growth temperature (OGT) suggests that positively charged amino acids stabilize the elongation complex during the critical early rounds of elongation. We point out that the adenine-enriched lysine codons (AAR) and adenine residues occurring before the start codon have a synergistic effect resulting from their ability to promote mRNA -30S association.

## Introduction

Lysine is known to drastically affect protein synthesis when present within nascent polypeptide chains. During protein elongation, the positive charge carried by this amino acid encounters the negative charges of the phosphate backbones of rRNA in the exit tunnel, which slows down translation^1–3^. According to O’Brien and coworkers^3^, positively charged amino acids slow down elongation by pulling away the peptidyl-tRNA from the A site, thus impairing peptide bond formation. One would therefore expect the presence of this amino acid to be minimal along coding sequences when a high rate of elongation is critical for gene expression.

There is, however, a situation documented in bacteria where encoded lysine residues were demonstrated to have a strong positive effect on translation, a phenomenon that is not considered in most recent studies, although it was highlighted already more than 20 years ago. Together with asparagine, a lysine in position 2 was found to increase protein synthesis by more than one order of magnitude as compared to the least effective amino acids, among them glycine and alanine^4^. Asparagine and lysine have dissimilar side chains, which makes it difficult to relate the effect to the amino acid, although both terminal groups may interact with nucleotides^5^. However, these two amino acids are encoded by contiguous codon families highly enriched in adenine (resp. AAY and AAR, where Y=pyrimidine and R=purine), suggesting that this base plays an important role in the observed enhancement, a possibility corroborated by several studies demonstrating that adenine residues present around the start codon help mRNA recruitment by the 30S subunit^6–10^. Thus, it appears that at least two separate effects have to be considered in relation to encoded lysines at the beginning of coded sequences: a contribution to 30S binding by lysine codons, and the interaction of the side chain with the exit tunnel near the peptidyl transferase center (PTC). Although this interaction was found to slow down translation, it may contribute to the stabilization of the elongation complex by bridging the two ribosome subunits or prevent peptidyl-tRNA drop-off during the early rounds of elongation, which are critical^11–13^. Noticeably, a SKIK peptide tag encoded by the A-enriched coding sequence UCUAAAAUAAAA in pos. 2-5 was found by Ojima-Kato et al.^14^ to improve the yield of expressed recombinant proteins by 30-fold. A similar SKIVKI tag was more recently identified by Lipońska et al.^15^ by investigating the first 7 codons of *enolase*, a highly expressed gene in *E. coli*. An inverse effect was independently shown by Chadani et al.^12^, who found that the substitution of IKKIF into IGGIG in positions 2 to 6 in the *YeaD* gene leads to a significant drop in the translation continuation index (TC index) defined by these authors, although they attribute the observed decrease only to the drop in the bulkiness of the amino acids. Djuranovic and collaborators^13^ investigated all possible amino acids/codon sequences occurring in positions 3 to 5, and identified typical motifs with which expression is either improved or impaired. It turns out that motifs with which expression is improved most often include a lysine (e.g., K_3_I_4_H_5_, I_3_G_4_K_5_). This motivated us to reanalyze Verma et al.’s eGFP score datasets^13^ and establish these scores as a function of the number of lysines and some other amino acids and their associated codons present in positions 3 to 5. We found a strong positive correlation between eGFP scores and the number of lysine, asparagine, and some other amino acids with A-enriched codons. These results prompted us to check whether bacterial species may take advantage of these effects to increase the yield of expressed proteins while using these codons at the beginning of coding sequences. We found a clear statistical excess of lysine at position 2, constituting the maximum of a peak that spreads down to position ∼10, a signal observed in a large majority of bacterial species and in some Archaea, but not in eukaryotic species. This peak is complemented by an arginine peak in some species living at high temperatures. Our analysis leads us to suggest that both the early sequence of the mRNA and the corresponding amino acids encode the basal level of protein expression in Bacteria and possibly in Archaea, but not in Eukaryotes.

## Materials and Methods

### Analysis of eGFP fluorescence signals of constructs randomized in positions 3 to 5

A very large collection of measurements of eGFP signals as a function of the amino acids/codons present in positions 3 to 5 of constructs expressed in *E. coli* was made available by Verma et al.^13^. These signals quantify the efficiency of translation from the fluorescence of cell-sorted *E. coli* with single eGFP inserts. We used these data (Supplementary data 3 in Verma et al.) to establish average eGFP scores as a function of the number of each kind of amino acid and specific codons present at these positions.

### Cell-free transcription-translation

Cell-free gene expression was carried out using an *E. coli* TXTL system described previously^15^, and prepared from the *E. coli* strain BL21-Δ*recBCD* Rosetta2 in which the *recBCD* gene set is knocked out to prevent the degradation of linear DNA^16^. The preparation and usage of the TXTL system were the same as reported in earlier studies^15,17^. Briefly, *E. coli* cells were grown in a 2xYT medium supplemented with phosphates. Cells were pelleted, washed, and lysed with a cell press. After centrifugation, the supernatant was preincubated at 37 °C for 80 min. After a second centrifugation step, the supernatant was dialyzed for 3 h at 4 °C. Following a final centrifugation, the supernatant was aliquoted and stored at −80 °C. The TXTL reactions comprised the cell lysate, NTPs and amino acid mixtures, maltodextrin (30 mM) and ribose (30 mM), magnesium (2-5 mM) and potassium (50-100 mM), PEG8000 (1-2 wt. %), water and the DNA to be expressed. TXTL reactions were incubated at 30 °C in 1.5 ml tubes (10 µL reactions) for 12 h. The synthesis of eGFP and mCherry was measured on 96-well plates using an Agilent Biotek H1M plate reader.

### Reporter protein quantification

eGFP and mCherry signals were quantified on an Agilent Biotek H1M plate reader using a calibration curve. The calibration curve was determined using pure recombinant eGFP (Cell Biolabs, STA-201) and pure recombinant mCherry (Abcam, ab199750) following a procedure described earlier^15^.

### DNA preparation

All DNA sequences are listed in **Supplementary Table 1**. We used linear DNAs. DNAs were obtained by PCR or purchased (Twist Biosciences, IDT). DNA stock solutions were quantified with a spectrophotometer (ThermoFisher Scientific, NanoDrop 2000).

### Amino-acid frequencies near the N-terminus in proteomes

Bacterial and archaeal proteomes were retrieved from the TEMPURA database^18^ and selected when they possessed both a “Topt_ave” value and an “assembly_or_accession” identifier in the database as well as a corresponding cDNA file (*cds_from_genomic.fna.gz) downloadable from the NCBI ftp service. This selection yielded 830 bacterial transcriptomes and 166 archaeal transcriptomes out of the 8640 entries of the TEMPURA database (200617_TEMPURA.csv release). The eukaryotic selection was downloaded from the NCBI assembly query with “eukaryotes[organism] AND “reference genome"[RefSeq Category]” (**Supplementary Table 2**), which provided 7 representative examples, to which green algae and fission yeast were manually added from the database to get the 9 typical eukaryotic species shown in **Figure 4C**. Downloaded cDNA file versions (*_cds_from_genomic.fna.gz) are listed in the README file of the dedicated GitHub repository (see **Code availability**). The GitHub repository contains home-made scripts to process proteomes and compute amino-acid or codon counts and peak values (see definition below) of the first 20 or 50 amino-acid positions. These scripts rely on tools of the EMBOSS suite^19^: transeq, prophecy, and geecee. The use of conda environments, based on the bioconda software distribution^20^, and a detailed example with 2 species from the 3 domains of Life are shared so as to allow the reproducibility of the analysis.

The statistical excess of lysine and some other amino acids from position 2 to position 10 in whole proteomes was calculated as follows:

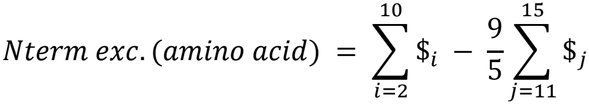

Where $*_i_* and $ *_j_* refer to the values at positions *i* and *j* from the N-terminus.

The calculation of *Nterm exc.* is based on an examination of bacterial proteomes, which revealed that this excess usually reaches a baseline around position 10. The next 5 positions (positions 11 to 15) were used to normalize any statistical deviation occurring from position 2 to 10. In the case of lysine and some other amino acids such as asparagine and arginine, the excess usually has a maximum at position 2. Representative species are displayed in **Figure 4**. Their OGTs were retrieved from the TEMPURA database^18^, or retrieved manually from specific references for the following species: *Bacillus subtilis subsp. subtilis str. 168*, *Caulobacter vibrioides* NA1000^21^, *Staphylococcus aureus subsp. aureus* NCTC 8325^22^, *Escherichia coli str.* K-12 *substr.* MG1655, *Streptococcus pyogenes* NCTC12064^23^, *Mycoplasma capricolum*^24^, *Thermodesulfovibrio aggregansn*^25^, *Thermus thermophilus*, *Thermotoga maritima*, *Haloarcula marismortui*^26^, *Halobacterium salinarium*^27^, *Methanobrevibacter smithii*^28^, *Methanococcus volta*^29^, *Haloferax volcanii*, *Archaeoglobus fulgidus*, *Methanocaldococcus jannaschii*, *Pyrococcus furiosus*, *Arabidopsis thaliana*^30^, *Caenorhabditis elegans*^31^, *Chlamydomonas reinhardtii*^32^, *Danio rerio*^33^, *Drosophila melanogaster*^34^, *Homo sapiens*, *Mus musculus*^35^, *Saccharomyces cerevisiae*^36^, *Schizosaccharomyces pombe*^37^.

### Codon frequencies at the beginning of coding sequences

For *E. coli* and *T. thermophilus*, we focused on codon usage relative to the amino acids lysine and arginine, the two positively charged amino acids exhibiting a statistical excess at the N-terminus in most species (for lysine, as exemplified with *E. coli*) and in a few species with high OGT (for arginine, as exemplified with *T. thermophilus*). The following ratios were calculated:

Lysine codons:

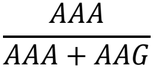

Arginine codons:

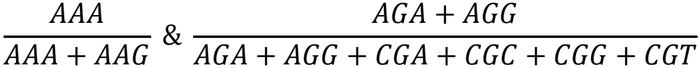

Counts were made on the first 150 nucleotide positions of the coding sequences (CDS). When the denominator of the ratios was below a threshold of 10, no value was calculated.

## Results

### Lysine codons increase the yield of protein in positions 3 to 5

The very large collection of measurements of eGFP expression in *E. coli* as a function of the amino acids/codons present in positions 3 to 5 made available by Verma et al. (2019)^13^ was used to establish eGFP scores as a function of the number of each kind of amino acid present at these positions, an analysis which was not performed in the original study.

**Figure 1** reveals a strong positive dependence between the number of lysine codons and eGFP synthesis, in agreement with results obtained by Looman et al.^38^ and Stenström et al.^4^ in position 2, where this amino acid was found to provide the highest efficiency together with asparagine^38,4^. In positions 3 to 5, this encoded amino acid has also a similar effect compared to lysine (**Figure 1A**). Considering the 50 highest (4.56 – 4.84) and the 50 lowest (2.46 – 1.79) eGFP scores of all triplets in position 3 to 5 (**Figure 1B**), it can be noticed that the encoded amino acid composition of the triplets with the highest scores consistently includes the 5 amino acids with the highest scores (Asn, Lys, Tyr, His and Gln, in green), while a similar phenomenon occurs for the triplets with the lowest scores, that include Gly, Asp, Glu, Pro and Trp (in red). Although these 5 amino acids do not comprise all the amino acids with the lowest scores in **Figure 1**, they were documented to constitute major impediments to early elongation events^4,12,13,39,40^.

**Figure 1.**
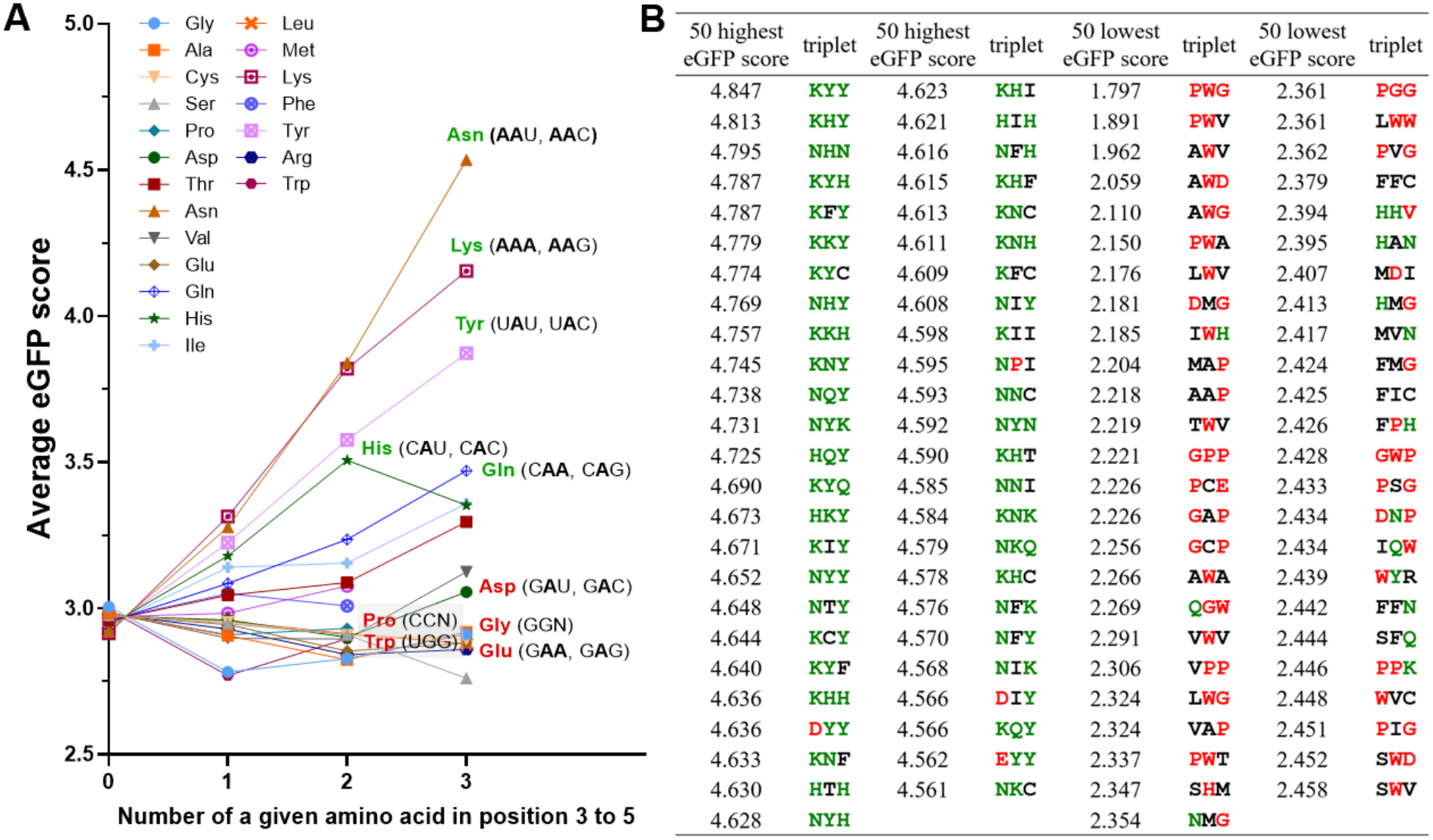
Effect of the amino acids and associated codons in positions 3 to 5 on the efficiency of translation, as established with an eGFP reporter expressed in FACS-sorted *E. coli* bacteria^13^. A) effect of the number of a given amino acid and associated codons in positions 3 to 5 (n = 0 to 3 instances; when n < 3, the other positions within pos. 3 to 5 are occupied by any of the other 19 encoded amino acids). Adenine residues are highlighted in bold. B) List of the 50 triplets within pos. 3 to 5 with which the yields of protein expressed as established with eGFP scores are the highest (left) and the lowest (right). Five amino acids promoting the highest yields are highlighted in green, while five amino acids known to be particularly inhibitory are in red. Results were obtained from the analysis of the values listed in Supplementary data 3 made available by Djuranovic and coworkers^13^. Average eGFP values were calculated only when at least five independent scores were established. For some heavily inhibitory amino acids (Pro, Trp), fewer than five or no eGFP values could be established with triplets.

Because lysine and asparagine are encoded by neighboring codon families (resp. AAR and AAY), one should wonder whether the effect relates to the codons or the aminoacyls, an aspect that was already considered in several other studies^4,13,41,42^. This issue is most intriguing since Stenström et al.^4^ pointed out that many A-enriched codons are associated with high yields of translation outputs when present in position 2. It can be noticed that the 5 amino acids with the best scores highlighted in **Figure 1** are all encoded by A in the second position of the codons. On the contrary, the two remaining amino acids encoded by A in the second position, aspartic acid and glutamic acid, have been found to constitute impediments to early elongation events. Together with proline, these two negatively charged amino acids can lead to a destabilization of the two ribosome subunits when present near the N-terminus^12^. These observations clearly demonstrate that in bacteria, both the amino acids and their corresponding codons have an impact on the outcome of translation when they occur just after the start codon.

### Cell-free synthesis assays

To further document the effect of the early mRNA/amino acid sequence on the efficiency of translation, we measured the cell-free synthesis of three eGFP and mCherry reporters enriched in adenine/lysine in the four positions following the start codon (strong, *str.*) and three such reporters enriched in glycine, proline, and tryptophan (weak, *wk.*) (**Figure 2A**). The three controls consisted of the unmodified sequences (ctrl1), of repeating the first four amino acids after the ATG (ctrl2), and of repeating the first four amino acids after the ATG but with a permutation of amino acids 2 and 3 (ctrl3). We observed that each of the three As/lysine-enriched sequences resulted in slightly greater synthesis of the reporters compared to the control (10-20% increase in synthesis), for both eGFP and mCherry (**Figure 2B**). Conversely, we observed a dramatic reduction in synthesis with the three sequences with weak inserts (60-120-fold reduction compared to the control) for both eGFP and mCherry (**Figure 2B**). The reason why controls ctrl2 and ctrl3 showed a reduction of expression compared to the unmodified fluorophore (ctrl1) is unclear; as the first four codons/amino acids are identical in the three controls, it might relate to mRNA sequence folding or fluorophore misfolding.

**Figure 2.**
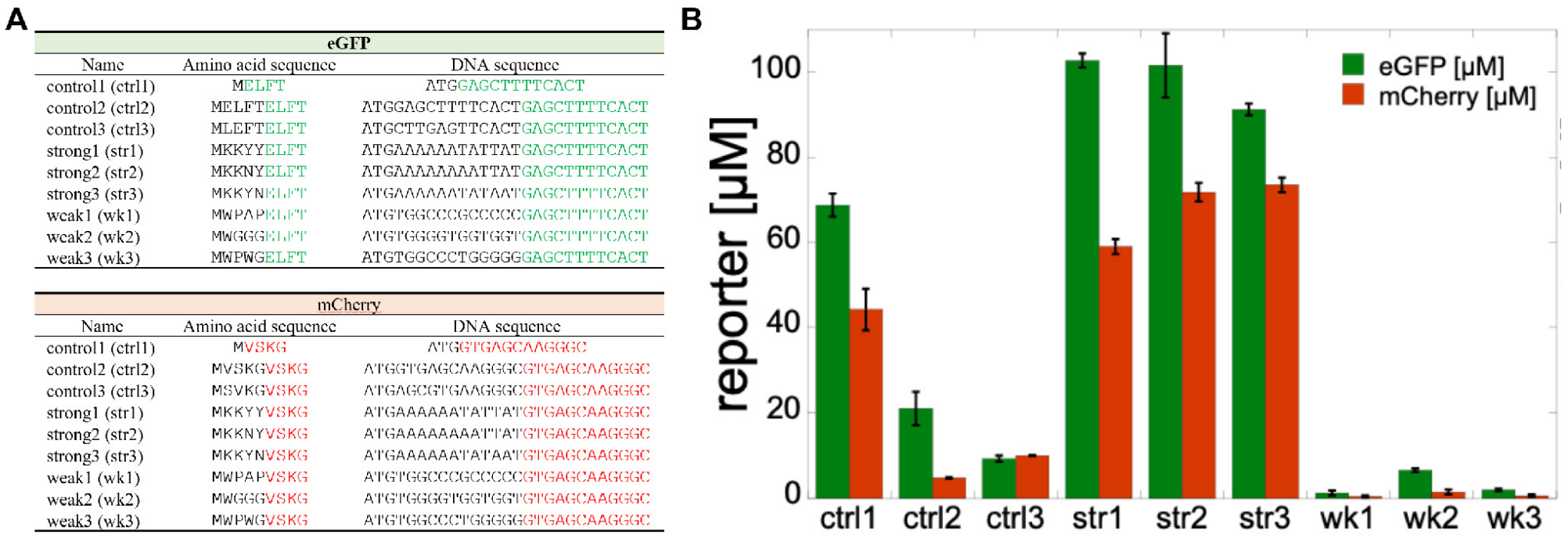
Effects of the codons/amino acids in positions 2 to 5 on *in vitro* synthesis of eGFP (green) and mCherry (red) reporters using an *E. coli* cell-free transcription-translation system. A) Three predicted strong amino acid sequences and three predicted weak amino acid sequences were added to the 5’ end of the eGFP and mCherry reporter genes, respectively. in green and red (see **Supplementary Table 1** for the complete DNA sequences of the constructs). The first five codons/amino acids of eGFP and mCherry are shown with the corresponding DNA sequence. Control1 (ctrl1) consists of the unmodified eGFP and mCherry sequences. Control 2 (ctrl2) consists of repeating the first four amino acids after the ATG. Control 3 (ctrl3) consists of the same repeat but with a permutation of amino acids 2 and 3. B) Each of the linear constructs was expressed in the cell-free system. Error bars are the standard deviation of triplicates. Fluorescence was measured after 12 h of incubation and quantified.

### Influence of each of the two lysine codons (AAA vs AAG) on elongation

The issue related to the presence of A residues in codons prompted us to check whether the eGFP scores plotted in **Figure 1** are different when lysines in positions 3 to 5 are encoded by AAA or by AAG. It turns out that AAA provides higher scores than AAG, observed when there is only a single AAA or AAG codon or two or three of these codons within positions 3 to 5 (**Figure 3**). In the first case, the large number of different codon contexts (AAA or AAG can occur in pos. 3, 4 or 5, and are flanked resp. by GUG/any codon, any codon/any codon and any codon/AGC), which provided similar results, makes it possible to affirm that the difference in average eGFP scores (t test, p < 10^-56^) is not due to the codon context, but likely due to the critical situation that defines the early rounds of elongation.

**Figure 3.**
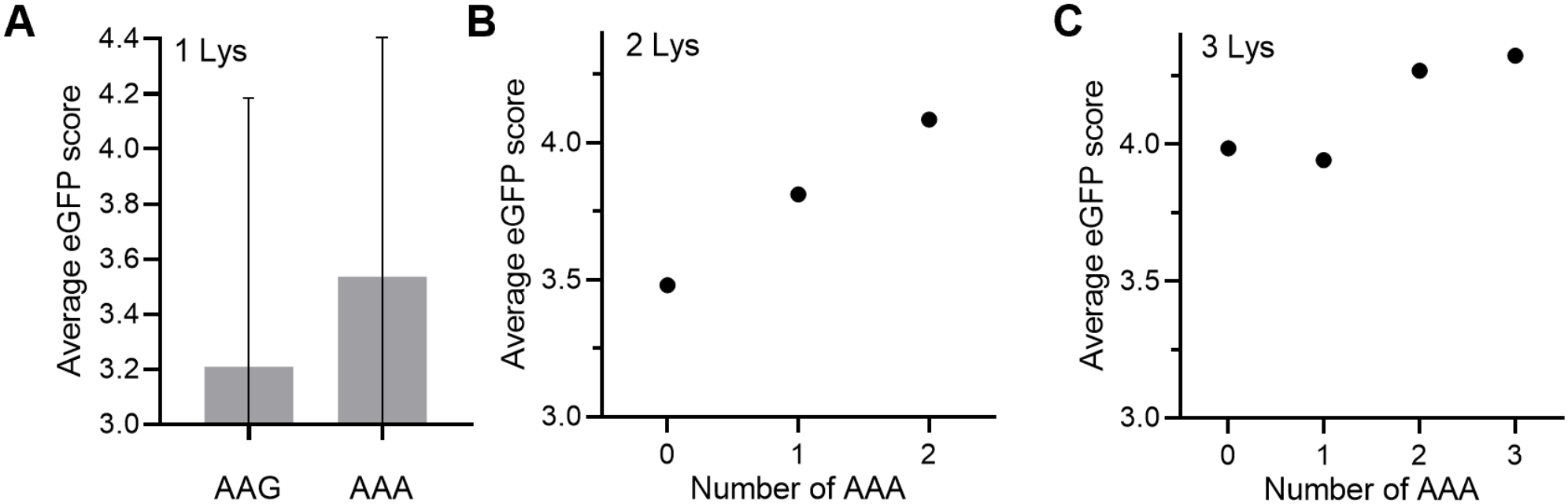
Effect of the number and nature of lysine codons (AAA and AAG) in positions 3 to 5 on eGFP scores. A) Average eGFP scores observed with one lysine codon, with either AAA or AAG codon (t test: n = 3700, 13,310, p < 10^-56^. B) Average eGFP scores observed with two lysine codons (with zero, one or two AAA codons). C) Average eGFP scores observed with three lysine codons (with zero, one, two or three AAA codons).

These results are in line with early expression data obtained by Looman et al.^38^ and Stenström et al.^4^ in position 2, where they found that AAA codons can generate an amount of protein up to twice as high as that generated by AAG, depending on the expression system (see Table 1 in Looman et al. and Table 2 in Stenström et al.). This surprising phenomenon may appear contradictory to more recent data reported in the literature^42–45^. Experiments by Koutmou et al.^43^ showed that when an insert of 6 to 12 consecutive AAG codons is present downstream an open reading frame in *E. coli* or *S. cerevisae* cells (i.e. not immediately following the AUG start codon), the output of protein becomes lower as the number of AAG repeats increases -as expected from the interaction of the encoded lysines with the ribosome exit tunnel, but the decrease in protein yields is significantly more pronounced when equivalent AAA repeats are present (Figure 1 in Koutmou et al.^43^) an effect that was further confirmed by Chandrasekaran et al.^44^.

Altogether, all these data reveal that not only the position of lysine codons, either very near the start codon or in the middle of an ORF, has a different impact on translation: their nature, either AAA or AAG, also has an opposite consequence on the yield of protein being generated. AAA codons result in more protein produced in the first case compared to AAG (**Figure 2**), while AAA generates a higher impediment when it occurs in the middle of ORFs^43,44^: according to Koutmou et al.^43^, it makes the ribosome prone to slide following the slowdown of the rate of elongation due to non-optimal configuration of the peptidyl-tRNA for peptide bond formation^3,44^, an effect which does not occur with AAG. The (*in vitro*) situation in which AAA repeats are present very near a start codon in conditions when cognate tRNAs for codons other than AAA/G and release factors are missing has been documented and showed that highly impeding codon slippage occurs in that case^44^. This extreme (non-physiological) situation, while difficult to interpret, further demonstrates the criticality of the early elongation events with respect to physico-chemical and structural constraints.

To get additional insights into the effect of lysine, asparagine and other amino acids near the N-terminus during translation, this region was analyzed in proteomes of large sets of bacteria, archaea, and eukaryotic species.

### An excess of lysine is present near the N-terminus of bacterial and archaeal proteins

Proteomes of Bacteria, Archaea and Eukaryotes were retrieved from the NCBI database, and the frequency of the amino acids was plotted along the first 20 positions from the N-terminus. **Figure 4** shows the results for some well-known species (additional plots are available in the **Supplementary Information**). It can immediately be noticed that a significant excess of lysine does occur, constituting a peak at position 2, which reaches the baseline towards positions 9-10 in all plotted species, suggesting that bacteria take advantage of the positive effect on translation of this amino acid, as highlighted in **Figure 1**. These graphs also reveal that, although asparagine confers the highest output of protein (**Figure 1**), only a much fainter peak of similar shape is present in all bacterial species. Considering the other three amino acids with the highest eGFP scores highlighted in **Figure 1**, tyrosine, histidine and glutamine, it is worth noting that none of them are overrepresented near the N-terminus. Furthermore, it can be noticed that Eukaryotes do not display any excess of the plotted amino acids, while Archaea display a mixed situation, some species exhibiting a peak while others have none, which appears to match their phylogenetic position in between Bacteria and Eukaryotes.

These data allow us to make a significant observation: bacteria and archaea growing at high temperature also have an arginine peak, which sometimes overtakes the lysine peak (e.g. *T. thermophilus)*. The arginine side chain has a higher p*K_a_* than lysine and remains fully protonated at high temperature, which suggests that, together with adenosine-enriched codons, the positive charge carried by these amino acids does contribute to the high output of proteins when they are encoded near the N-terminus. This observation prompted us to establish the values of the lysine and arginine peaks and those of the other amino acids with the highest eGFP scores as a function of OGT.

**Figure 5** reveals that the excess of lysine is highly variable in mesophile species. The average value remains approximately constant as the OGT increases. On the contrary, the excess of arginine, which is essentially absent in mesophilic species, tends to become higher on average, and thus may partially replace the lysine peak at high temperature (as it occurs for *T. thermophilus* and *T. maritima*, see **Figure 4**). The small peak of asparagine tends to completely disappear at high temperature, which is consistent with the decreasing intensity of the H-bond interactions that can be mediated by its side chain. A similar pattern is observed with glutamine, at an even smaller scale. While associated with high eGFP scores (**Figure 1**), Histidine and Tyrosine do not display any significant excess or deficit at the N-terminus. Among amino acids often associated with high eGFP scores, Isoleucine displays a slight excess at the N-terminus. Very similar patterns are observed in Archaea, however, with a noticeably lower amplitude of the signals.

**Figure 4.**
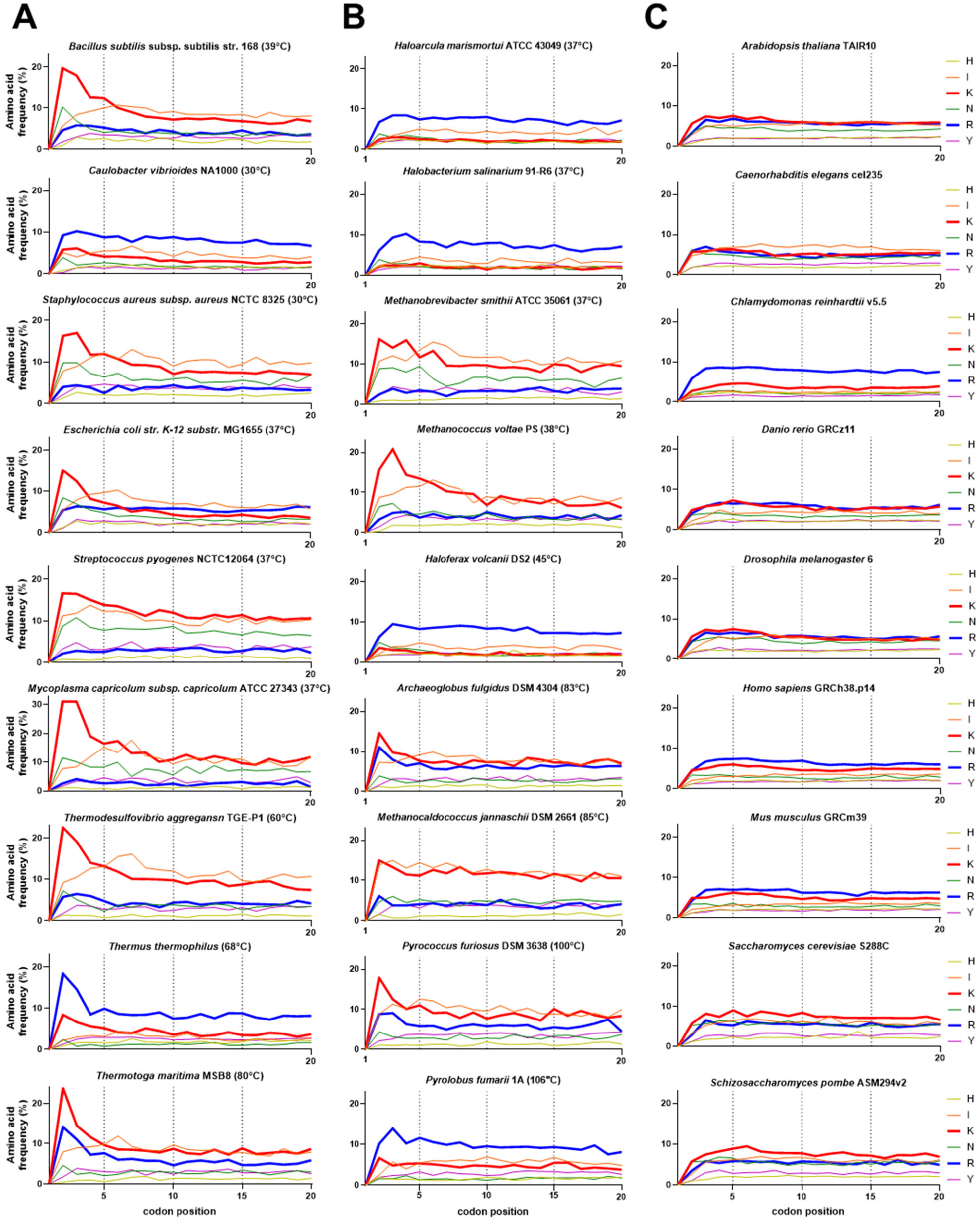
Frequency of the amino acids lysine (K), arginine (R), asparagine (N), histidine (H), tyrosine (Y) and isoleucine (I) along the first 20 residues from the N-terminus for 9 typical Bacteria (A), Archaea (B) and Eukaryotes (C). The optimal growth temperature is indicated in brackets for each bacterial and archaeal species. See Supplementary Information for additional plots.

**Figure 5.**
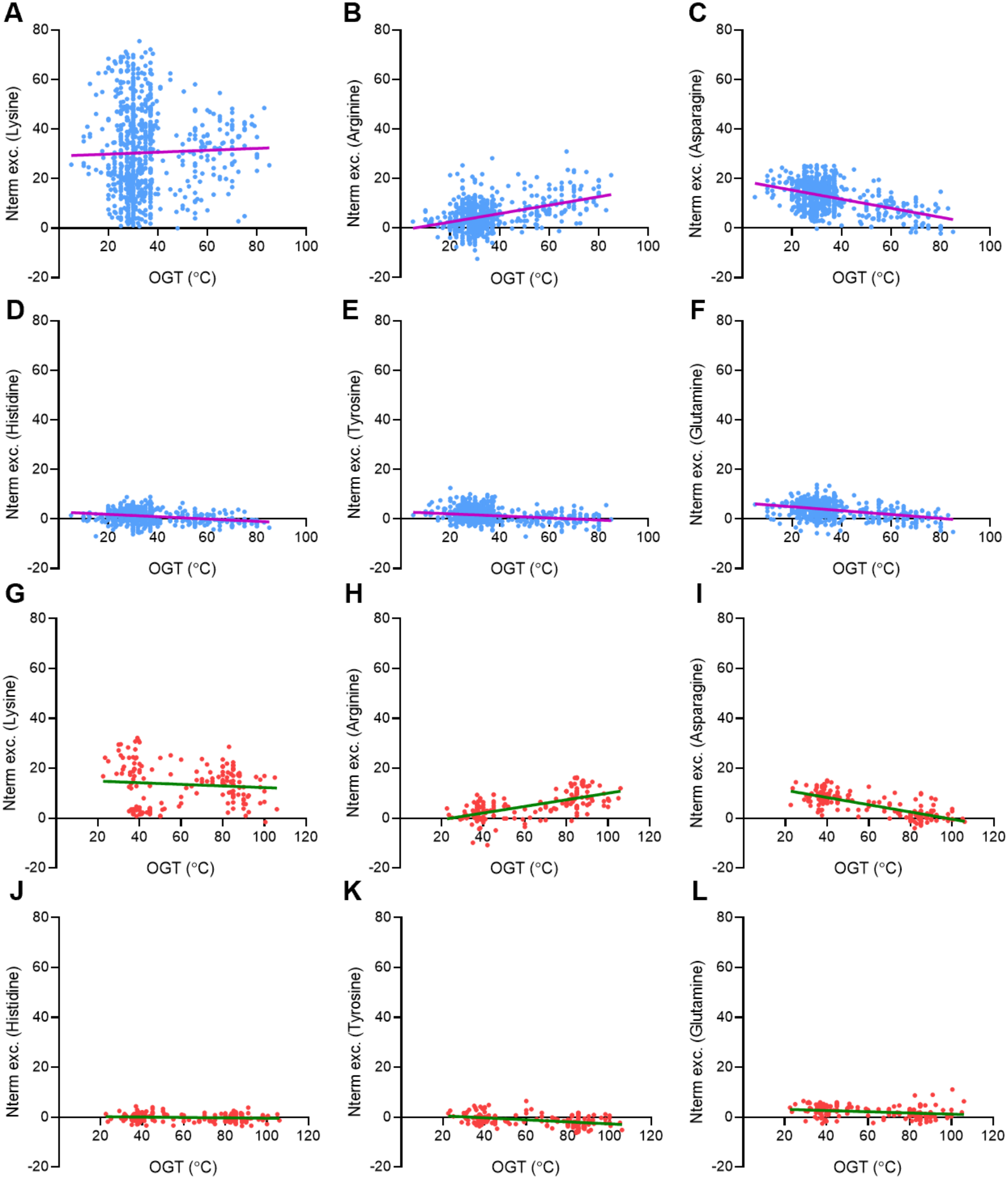
Amplitude of the excess at the N-terminus of lysine (A, G), arginine (B, H), asparagine (C, I), tyrosine (D, J), histidine (E, K) and glutamine (F, L) as a function of OGT in Bacteria (blue, A to F) and in Archaea (red, G to L) proteomes. In Bacteria, most sequenced species are mesophiles, which explains why a large amount of data occurs from ∼20°C to 40°C. See Material and Methods Section for the computation of Nterm exc.

### Lysine stabilizes the elongation complex during the early critical rounds of elongation

At this stage of the proceedings, it is appropriate to wonder how lysine and some other amino acids may increase the yield of a protein being synthesized when they are added at the very beginning of translation. Chadani et al.^11,12^ have highlighted that the two subunits of the bacterial ribosome are unstable during the first few rounds of elongation and can dissociate, a phenomenon they managed to differentiate from peptidyl-tRNA drop-off. They found out that nascent proteins significantly contribute to the stability of this association by bridging the two subunits, a fundamental property which is impaired when destabilizing residues are present within the nascent chain: they identified acidic amino acids (D, E) and proline (P) as typical amino acids prone to induce ribosome dissociation, while bulky residues have a stabilizing effect.

The effect of positively charged amino acids can be quite naturally understood within this frame of analysis. Because lysine side chains and other positively charged amino acids can bind to rRNA phosphate groups near the PTC, they may prevent ribosome dissociation by anchoring the large subunit to the small one (**Figure 6**). Another possibility is that this anchoring would prevent peptidyl tRNA drop-off. It is unclear yet which of the two possibilities mostly occurs, but both events eventually result in an abortion of translation^12,46^. Importantly, as an mRNA spans only about 5 codons downstream of the start codon inside the mRNA channel of the 30S, the statistical excess of lysine down to codons 9-10 clearly suggests that this amino acid has a significant role in stabilizing the early elongation complex, a property that adds up to the adenine effect in 30S recruitment mediated by its codons (see below).

**Figure 6.**
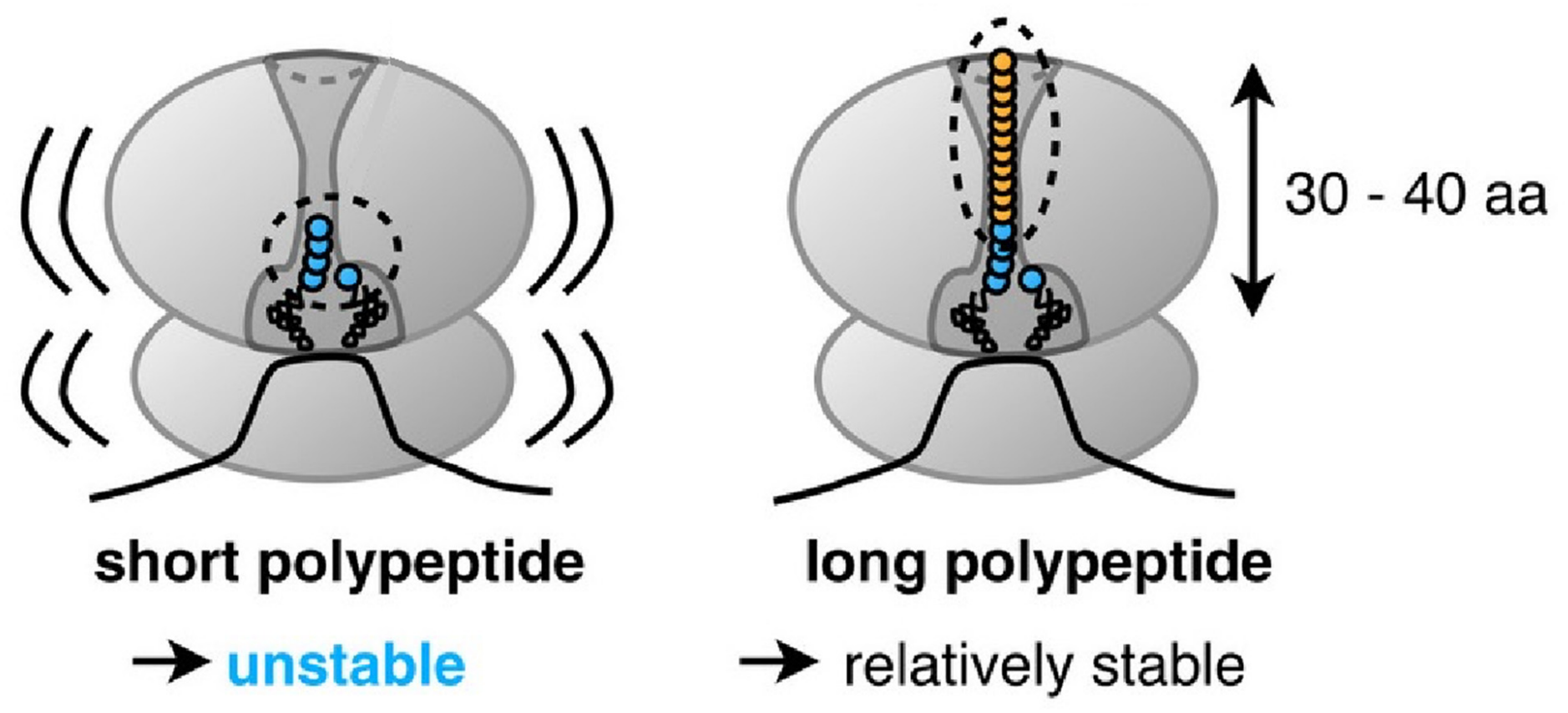
When the nascent peptide is just a few residues long, the ribosome is unstable, and the two subunits can dissociate (left). The nature of the amino acid residues (in blue) has a strong impact on stability, D, E, and P being destabilizing (Chadani et al.^12^), while positively charged amino acids are stabilizing (this paper). When the peptide is long and well inserted inside the exit tunnel, the two ribosome subunits are more stably associated (right). This cartoon is an adaptation of Figure 1b of Chadani et al.^12^, with modifications.

### Why do AAA codons increase protein outputs compared to AAG codons when they occur at the beginning of translation?

**Figure 2** shows that slightly but significantly lower scores are observed with AAG compared to AAA in positions 3 to 5. Consistently, reductions of 27%, 53% and 16% in protein output were observed in three different constructs by Looman et al.^38^ and Stenström et al.^4^ when AAA was replaced by AAG in position 2. The binding affinity of the single *E. coli* lysine isoacceptor tRNAlys_uuu_ to an AAA codon is, however, likely only moderately higher than for AAG (with which a wobble interaction must occur at the third position). A clue to interpret this phenomenon is given by the translation of mRNAs with asparagine codons (AAU or AAC) in position 2. Similarly to the situation with lysine, there is also only one tRNA species (tRNAasn_quu_) which decodes both codons in *E. coli*. Both Looman et al. and Stenström et al. found that AAU provides higher protein outputs than AAC in their constructs (increases resp. of 100%, 21% and 1.05%)^38,4^. Thus, contrary to the situation with lysine, the highest protein output is observed when a wobble interaction occurs at the third position, indicating that the effect does not originate from tRNA-codon interaction (as already suggested by Looman et al.^38^) but from the mRNA. Several investigations have highlighted that the segment between the SD sequence and the start codon and the first 5-10 codons are biased towards an enrichment in A and U, which prevents the formation of stable mRNA secondary structures near the start codon, and thus enables an optimal association of the ribosome with the template^47–49^. This enrichment can be partially achieved through the degeneracy of the genetic code without affecting the nature of the encoded amino acids^49^, as highlighted above with AA[A/G] and AA[U/C] codons. However, the AU enrichment is clearly biased toward adenines^7,9,10^, and while adenine is less prone to generate secondary structures than U^48^, the observed effect of single G-to-A substitution appears to be too important to be solely explained by secondary structure. Based on folding simulations of their constructs, Stenström et al.^4^ and Brock et al.^7^ already ruled out folding as the source of the effects they observed. The study by Brock et al.^7^ suggests that the reason for the high enhancement provided by adenine residues is their ability to promote mRNA – 30S association, and a clear statistical excess of adenine is present upstream and downstream of the ATG start codon in *E. coli* (see Figure 5A in Saito et al.^10^). It should be mentioned that the connection between adenine enrichment and efficiency of translation was already noticed in other contributions^6,8^. Although the physical basis of this effect still needs to be clarified, at least two possibilities may be considered:

Studies on poly-A–*Pan2* association show that the helical structure of poly-A can be specifically recognized and is significantly impaired by G inclusions, with C and U having a smaller effect on binding propensity^50^. Although this possibility is appealing, the data by Brock et al.^7^ show that single G-to-A mutations in mRNA segments with low content of adenine have a strong positive effect, suggesting that no helical structure is involved, which could explain the phenomenon.

Another possible explanation which, as far as we know, has not already been suggested, is a hydrophobicity effect: in conjunction with the ability to reduce secondary structure formation, adenine residues promote the migration of the mRNAs into the 30S mRNA channel. Among all RNA canonical bases, adenine is indeed the most hydrophobic one^51^. Shih et al.^52^ established the following order of decreasing hydrophobicity: purine > thymine > adenine > uracil > pyrimidin-2-one > hypoxanthine ≥ cytosine ≥ guanine. Once the Shine-Dalgarno sequence is captured by the anti-Shine-Dalgarno of the 30S, the mRNA must slip into the mRNA channel, a 3D to 1D dimensional transition requiring desolvation, which is highly expected to be rate limiting. Alternatively, mRNAs without a Shine-Dalgarno sequence but enriched in adenines^6,8,10^ would directly slip into the mRNA channel without requiring anti-Shine-Dalgarno anchoring^53^. While ribosomal protein bS1 was found to be involved in mRNA capture^53–56^, this protein is absent in many bacterial species with small genome^57^, some of them (such as *M. capricolum*) still exhibiting a significant excess of adenine near the start codon (and thus a lysine peak, **Figure 4**), which suggests that the adenine effect is not directly connected with the ability of bS1 to catch the mRNA. It also appears that there is no direct connection with IF1-IF3 since, according to their material and methods section, the binding assays of Brock et al.^7^ do not include initiation factors. It should be noted that mRNA -30S association was found to occur independently of initiation factors^58^. The hydrophobicity hypothesis appears compatible with the observation that single G-to-A mutations have a strong positive effect on 30S binding^7^: once even a single adenosine gets trapped inside the mRNA channel, this would speed up the accommodation of the remaining part of the mRNA strand. Interestingly, the mRNAs used to obtain the crystal structures that have revealed the path of the mRNA in the 30S mRNA channel have a high enrichment in adenine^59^, likely because they were most efficient at associating with the 30S. The path of the mRNA in contact with the ribosome spans from -15 to +16 residues^59^, which approximately matches the region where an enrichment of adenine was found by Saito et al.^10^, although the enrichment fades earlier, around the +12 position in *E. coli.* Because adenines would not be expected to influence ribosome binding after residue +16, the relative frequency of AAG (vs AAA) can be anticipated to increase at that point, and reach similar values. To our surprise, this effect does not occur (**Figure 7**), and AAA is still overrepresented compared to AAG, at least in *E. coli*, perhaps because AAA provides a more optimal association with the tRNAlys_uuu_ lysine isoacceptor. The statistical excess of lysine, however, spreads down to about +10 in codon counting (**Figure 4**), i.e., nucleotide +30, which is far beyond the mRNA segment that wraps around the 30S. This feature constitutes an additional element supporting that lysine itself has a stabilizing property in addition to the adenine effect mediated by its codons.

**Figure 7.**
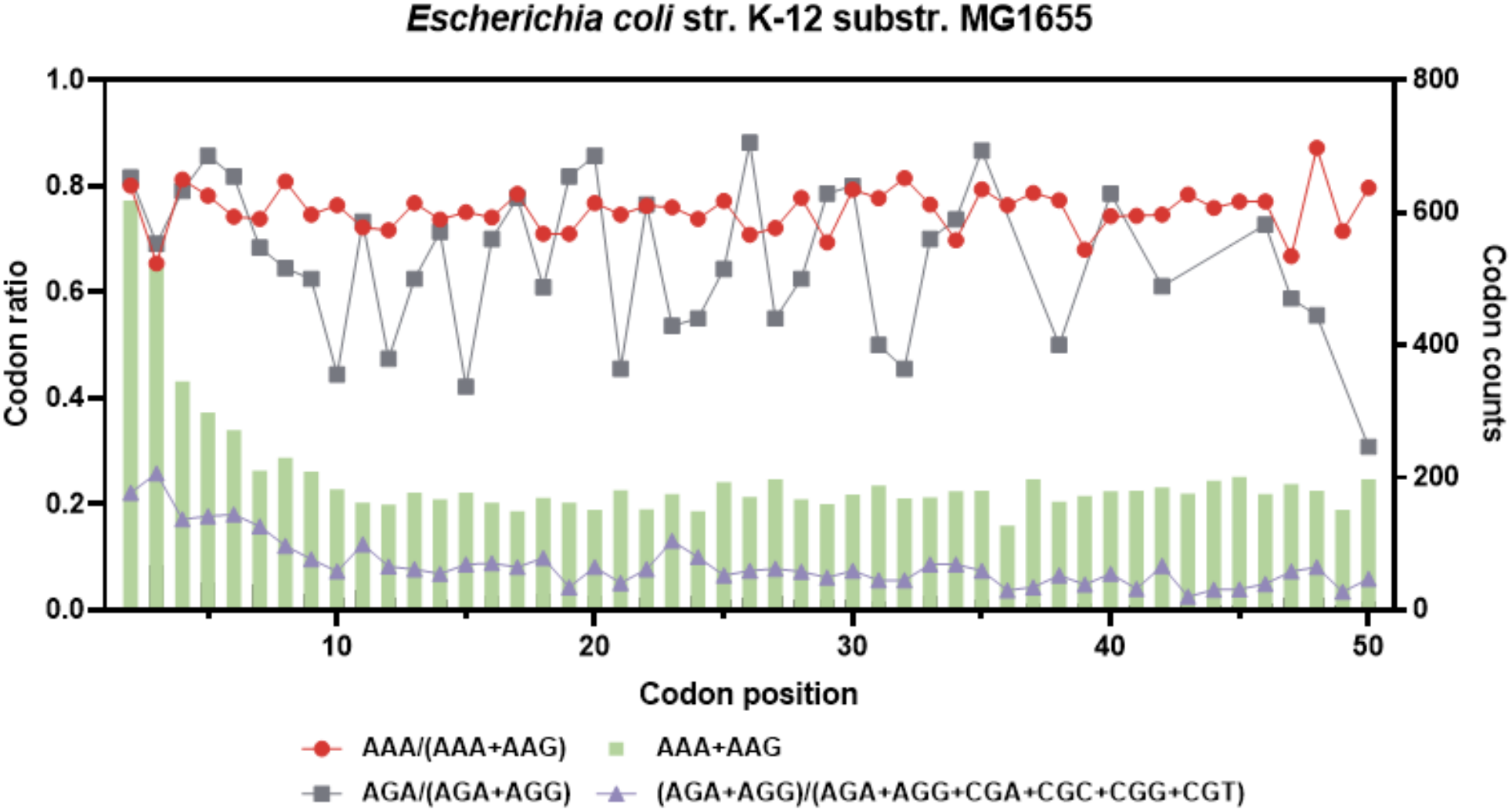
Ratio of codon usage within codon families AAR (lysine), AGR (arginine), and AGR with respect to CGN (arginine) in *E. coli*.

Summing up, the above analysis suggests remarkable synergistic effects implemented in the genetic code: when encoded near the start codon, lysine and its associated codons combine the possibility of minimizing mRNA secondary structure formation through the predominance of A residues, which concomitantly favor mRNA -30S association, while the positive charge of the side chain stabilizes the two ribosome subunits and/or prevents peptidyl-tRNA drop-off through anchoring during the first rounds of elongation.

### Arginine and its AGR and CGN codons

It should be emphasized that lysine and arginine, two positively charged (and large) amino acids, do not have the same effect on translation in *E. coli*, as revealed by their eGFP scores (**Figure 1**): only low eGFP scores are observed with arginine, consistent with the absence of a peak for this amino acid at the second position in most bacterial species. However, an arginine peak is present at the second position in some bacterial and archaeal hyperthermophile species (**Figures 3** and **4**), as exemplified by *T. thermophilus*. Since lysine and arginine codons are rather dissimilar, these data constitute a strong argument supporting a critical role of these amino acids in stabilizing the early elongation complex. In the case of *T. thermophilus*, the arginine codons are not expected to facilitate 30S binding given the preference towards CGN codons, which have a lower adenine content than AGR (**Figure 8**).

**Figure 8.**
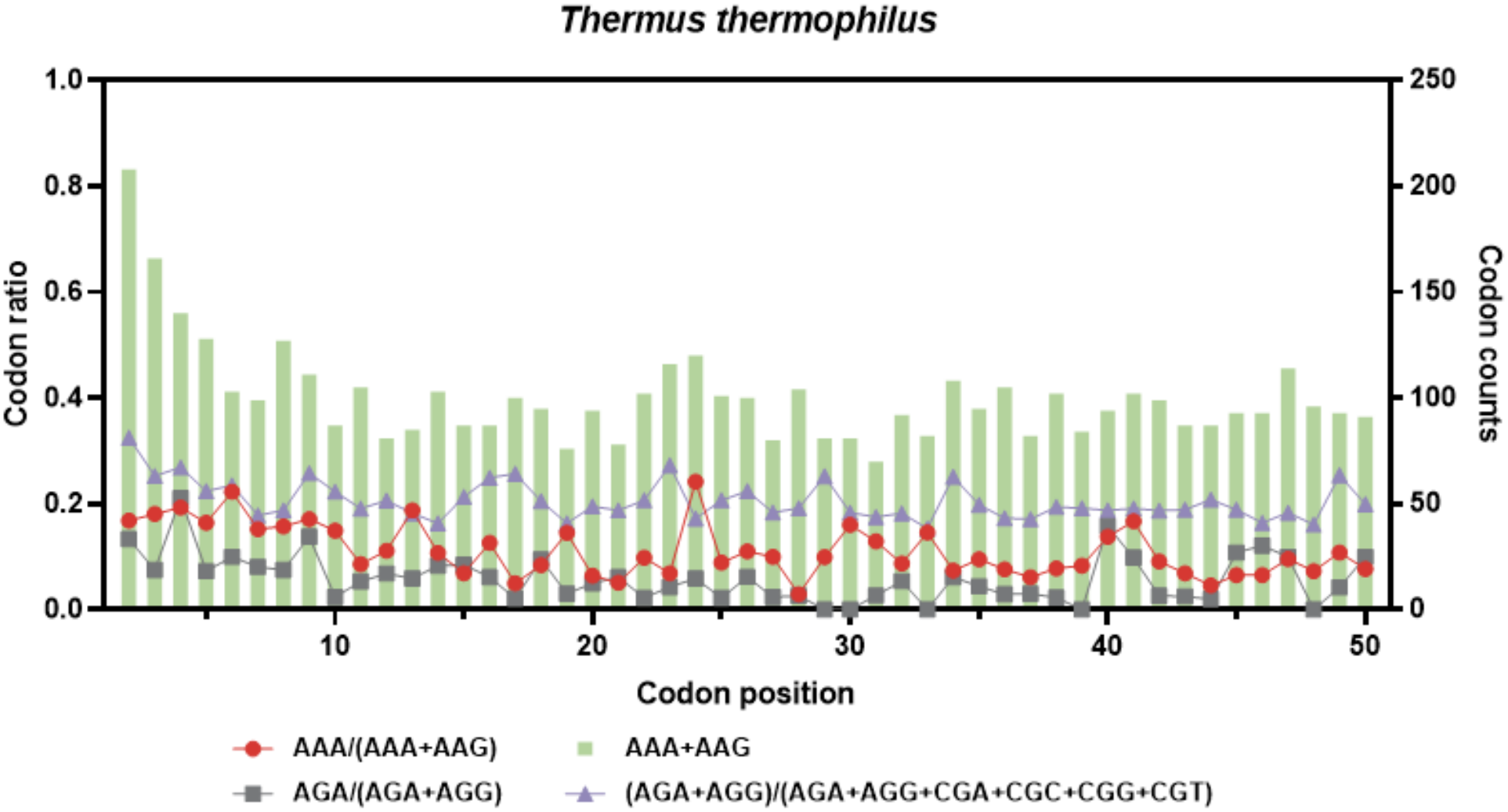
Ratio of codon usage within codon families AAR (lysine), AGR (arginine), and AGR with respect to CGN (arginine) in *T. thermophilus*.

The fact that arginine is not associated with high eGFP scores in *E. coli* may indicate that it binds too strongly to the exit tunnel in mesophilic bacteria, in such a way that it prevents a fluid progression of the tiny nascent peptide, which is suggested by molecular dynamics simulations^60,61^.

### Do ribosomes slide on AAA codons when they occur at the beginning of translation?

Some peculiar effects associated with lysine codons have been uncovered by Koutmou et al.^43^, who have investigated the *in vitro* translation of a very short open reading frame containing 2 to 4 lysine codons immediately following the start codon, followed by 0 to 2 additional codons encoding different amino acids. They found that if only lysyl-tRNA in the form of a ternary complex is provided (with no other aminoacyl-tRNA or release factors), ribosome sliding occurs on AAA-encoded lysine but not on AAG-encoded lysine. Sliding leads to an addition of extra lysines, a signature of a sliding event in such cases^43^, which puts the translation complex out of frame and eventually triggers quality control mechanisms leading to the degradation of translation products *in vivo*^42^. Thus, by setting translation into a pause, they have revealed that a peptidyl-tRNA_uuu_ can slide on stretches of AAA codons but not on AAG codons, an effect that was found to also occur with tRNA^lys^ misacetylated with valine, although at a pace ten times slower^42^. When all tRNAs and release factors are present, only a faint signal of sliding is observed with stretches of three consecutive AAA codons (Figure 5 in Koutmou et al.^43^), which becomes more pronounced as the number of AAA repeats is increased, an effect which does not occur with AAG codon repeats (Figure 4 in Koutmou et al. 2015, Extended Figure 1C in Chandrasekaran et al. 2019, and Figure Ev6 in Tesina et al. 2020)^43–45^. Altogether, it appears that for a low number of AAA codon repeats and optimal concentrations of all tRNAs, sliding only marginally occurs, and has an impact during the early rounds of elongation that is insignificant compared to the gain obtained in mRNA -30S binding and stabilization of the elongation complex by lysine codons and lysine side chains.

### Summary and discussion

Stretches of lysine codons in the middle of mRNAs have long been found to inhibit translation, a phenomenon ascribed to the interaction of the lysine side chain with the rRNA of the exit tunnel and the slippery nature of poly-A within the ribosome decoding center^1–3,43–46^.

Extending the reach of earlier discoveries, the present work shows the evidence that when they occur at the beginning of bacterial translation, lysine codons and lysine side chains have an *inverse* effect: they significantly increase the output of proteins through a synergic effect rooted in the genetic code: while the codons significantly favor mRNA -30S association, the interaction of side chains with the exit tunnel nearby the PTC subsequently stabilizes the early elongation complex. It explains why a clear statistical excess of this amino acid is present at the N-terminus of bacterial proteomes, an excess which is less pronounced in Archaea and apparently absent in Eukaryotes.

These enhancing effects may occur because translation initiation and the early elongation steps constitute a bottleneck in bacterial protein expression: the capture of the Shine-Dalgarno sequence by the anti-Shine-Dalgarno and, critically, the insertion of the mRNA into the 30S mRNA channel constitute a barrier to the establishment of the early elongation complex, while the instability of this complex during the first ∼10 rounds of elongation may lead to abortion if it is not sufficiently stabilized by the nascent polypeptide chain. While significant progress has been achieved^10,58,62^, the rules governing the assembly of the elongation complex, from free mRNA, 30S and initiation cofactors, to the elongation-competent complex are still not fully understood. It is relevant to emphasize that the Shine-Dalgarno sequence is dispensable for translation initiation in many mRNA transcripts^10,53^, suggesting that other features are essential in ensuring the recognition and capture of the mRNA by the 30S. This is where adenine residues appear critical. Brock et al.^7^ have highlighted that adenines significantly favor the transfer of the mRNA from the cytoplasm into the 30S mRNA channel (ribosome binding), through an effect we hypothesize to relate to hydrophobicity. At this point, it is important to bring into the discussion a recent study by Liponska et al. (2025)^41^, who put forward a different interpretation of the adenine effect. Based on their own investigations, they suggested that the formation of the elongation-competent complex (EC) from the initiation complex (IC) is the critical step determining the final output of protein, instead of the initial association between mRNA and 30S. This possibility is supported by 30S – mRNA filter binding assays in which the A-rich translation-boosting tag (TBT, described above) and an equivalent TBT_G_ tag depleted in A and enriched in G were found to bind the 30S with a similar affinity^41^. Although the discrepancy between this observation and the data by Brock et al.^7^ will require clarification, the latter investigation (seemingly unknown of Liponska et al.^41^) was based on a higher variety of samples. The physical effect mediated by adenine that would promote a fast transition between EC and IC (which, in the model, prevents the degradation of the mRNA) is not clarified by the authors, but a cover illustration suggests that the insertion of the mRNA in the 30S mRNA channel might be critical indeed.

Once translation is initiated, the elongation complex is still unstable because the peptide is small and cannot anchor the P-site tRNA inside the exit tunnel, an issue which has been thoroughly investigated by Chadani et al.^12,46^. This is where the positive charge of the lysine side chain kicks in, which may stabilize this association and thus mitigate such abortion events. The sum of these effects ensures translation to best overcome the bottleneck of initiation, resulting in a large amount of protein output. Importantly, lysine is also associated with a short protein lifetime when encoded at the 2nd position, according to the N-end rule^63,64^. In a context of highly enriched adenines, it implies that this amino acid promotes high bursts of proteins that are subsequently rapidly degraded, a property which may be critical to certain metabolic processes, e.g. during the exponential phase. Another property which may contribute to explaining why lysine is often present near the N-terminus is the possibility of regulation of protein activity through lysine acetylation^64^. The N-end rule might explain why asn/AAY, despite being a similar booster of protein expression (**Figure 1A**, see Looman et al.^38^ and Stenström et al.^4^ for the effect specific to pos. 2), is less frequently encoded in the 2nd position, because high bursts of proteins tagged with asparagine would be only slowly removed (asparagine confers a long lifetime), a situation which might be less often desirable in metabolic processes. A small excess still does occur in some species such as *Bacillus subtilis* and *Staphylococcus aureus* (**Figure 4A**; see also **Figure 5C** and **5I** for the global excess at the N-terminus).

Unlike lysine, the asparagine side chain mainly interacts with nucleobases, not phosphate groups^65^. These interactions occur through specific and strong hydrogen bonds^5^, which might explain why they may stabilize the two ribosome subunits or prevent peptidyl-tRNA drop-off. Interestingly, the signal for glutamine, which has a slightly longer side chain than asparagine and slightly fewer A-enriched codons, is very similar except for the amplitude (**Figure 1A**). Consistent with the possibility of peptidyl-tRNA anchoring by the side chain, the height of the small asparagine peak decreases with OGT in bacteria and archaea (**Figure 5**), as expected from the weakening of hydrogen bonding with temperature. Although it is supported by earlier studies on the interaction of lysine with the rRNA of the exit tunnel, the evidence of a stabilizing effect of lysine, arginine and asparagine side chains highlighted in the present analysis is indirect, and further experimental investigations are required to firmly establish this phenomenon.

#### A codon/amino acid tag as a primitive form of establishing the base level of protein expression

The amplitude of the amino acid frequency deviations near the 3’end is significantly smaller in Archaea compared to Bacteria (**Figure 5**). It suggests to us that the amino acid/codon effect stems from the ribosome structure, which is more evolved in Archaea, instead of the tRNAs, the core structure of which is essentially the same in both phylogenetic groups (with, however, some base modifications specific to each lineage). Most peptides of aborted translation events are just a few residues long^66^, implying that they only span along a small segment of the exit tunnel from the PTC, which is the most conserved region of the tunnel among the three domains of Life^67,68^. This may indicate that, while it does not rule out peptidyl-tRNA drop-off as a frequent event, the amino acid effect leading to predetermined abortion events mainly stems from the instability of the two ribosome subunits^12^ instead of peptidyl-tRNA drop-off. With a bigger and more complex architecture, the two subunits of the Archaea ribosome may be more stably associated, and thus less prone to dissociation during the early rounds of elongation than the bacterial ribosome. The few Eukaryotic species displayed in **Figure 4B** suggest that no such amino acid excess significantly occurs in this domain of Life, consistent with the possibility of an even higher stability of the association between the two subunits. Some amino acids such as aspartic acid and glutamic acid were still demonstrated to penalize the stability of the early elongation complex in Eukaryotes^69^. Thus, it appears that the instability of the elongation complex in Bacteria, and to some extent in Archaea *is used as a primitive form of mRNA expression control* through the few codons and amino acids tagging the segment following the start of translation, with AAR/lysine as a marker for high expression levels. It specifies a baseline of protein expression independently of any other effect. Combining this effect with the N-end rule encoded by the amino acid in position 2^63,64^, it turns out that the first few residues of any bacterial protein carry a tag for protein expression level *and* lifetime in the cell. Peptidyl-tRNA drop-off in bacteria was suggested by Nagao et al.^66^ to essentially result from quality control mechanisms resulting from decoding errors^66^. While this study is very well documented, most abortion events still do not result from errors (Nagao et al.^66^: Figure 4d, e) but from predetermined termination depending on the amino acid composition of the first few residues (this paper: **Figure 1**).

#### The region at the N-terminus encodes the entire expression program of bacterial proteins

In bacteria, about 10% of all expressed proteins bear a peptide signal at the N-terminus specifying their destination in the cell^70,71^. While four different types of peptide signals have been described^72^, the two most important ones, the general secretion (Sec) pathway and the twin-arginine translocation (Tat) system, responsible for the transport across the inner membrane, have an amino acid sequence that usually divides into three regions^72,73^:

- a positively charged N-terminus region,
- a central hydrophobic region
- a polar C-terminal region.

It immediately appears that the positively charged N-terminus region may play a double role in enhancing protein expression (through the presence of lysines) and ensuring correct protein export. Remarkably, however, a study centered on secretory proteins, in which some key elements related to the effect of lysine and AAA codon on translation were already noticed, concluded that a positive charge in the N-terminus region is not required for protein export^74^, a conclusion supported by other studies^74–78^. This positive charge might thus primarily reflect the need for high translation efficiency of exported proteins, although it may also play a role in keeping the net charge of the protein neutral^74,79^.

On the whole, it is now rather clear that the ∼10 nucleotides before the start codon and the codon/amino acid sequence following it determine to a large extent an expression program of bacterial and possibly archaeal proteins, independently of any activation or repression mechanism. This program comprises:

1. The *amount of protein* being expressed (specified by the mRNA sequence from the region of the Shine-Dalgarno motif down to the start codon and codons/amino acids from position 2 to about 10).
2. The *destination of the protein* in the cell (specified by a cleavable peptide signal at the N-terminus; about 10% of all encoded proteins in *E. coli*).
3. The *lifetime of the protein* in the cell (N-end rule, specified by the amino acid in position 2). This signal might combine with the signal for degradation recently identified at the C-terminus^80^, an issue which needs to be clarified. A possibility is that this signal might encode the lifetime of proteins when a cleavable peptide signal is present at the N-terminus.

Regarding the first aspect, the connection between protein expression and the sequence near the start codon has been noticed in several investigations, mentioned in the present analysis. However, as far as we are aware of, Looman et al.^38^ were the first to suggest that the first few codons *encode* the level of protein expression: “*The biased use of nucleotides 3’ to the start codon for regulatory purposes suggests that they are less important as coding triplets for the N-terminal amino acids of the gene product; instead, their choice is governed by constraints on gene expression levels.”*^38^.

Although further characterization of the statistics near the N-terminus of Eukaryotic proteomes is required, the absence of amino acid excess observed in typical species (**Figure 4C**) suggests to us that, owing to the stability of the elongation complex and the different mode of translation initiation, the ribosome of Eukaryotes has evolved to mostly free itself from the effect of the early codons on the level of expression, making the region encoding the N-terminus nearly entirely available for encoding protein structure and function.

## Supplementary Information

**Supplementary Tables:** DNA templates used in this study and eukaryotic selection on NCBI for the plot of **Figure 4C**.

**Supplementary graphs:** plots of amino acid frequencies near the N-terminus for bacterial and archaeal proteomes, see https://zenodo.org/uploads/15298412

**Supplementary files:** detailed calculation of Nterm exc. for each AA with mean CDS’GC%, OGT and isoelectric points (apply to 166 archaea, 830 bacteria, and 10 eukaryotes) and codon ratio values for *Escherichia coli* str. K-12 substr. MG1655 (GCA_000005845.2_ASM584v2) or *Thermus thermophilus* (GCA_002355995.1_ASM235599v1) see https://zenodo.org/uploads/17280239

## Code availability

This analysis source code is hosted on GitHub and released under the CeCILL v2.1 license (Compatibility with the GNU Affero GPL): https://github.com/i2bc/n_terminal_lysine.

## Acknowledgements

We would like to thank D. Gautheret for making this work possible. We are also grateful to Yuri Polikanov and Sergei Djuranovic for stimulating discussions. This work was sponsored by the National Science Foundation award ITE-2452482 (V.N.).

## Authors contribution

Claire Toffano-Nioche performed the main data collection, code writing, and data analysis. Ji Wang contributed to data analysis, figure preparation, and writing. David Garenne and Vincent Noireaux contributed to experiments, figure preparation, and writing. Jean Lehmann performed the overall analysis, wrote the manuscript, and supervised the project. All authors read and contributed to the manuscript.

