## Supplementary Tables 1 and 2 for "Encoded Lysines at the Beginning of Coding Sequences Increase the Output of Translation Through Both Their A-Enriched Codons and Side Chains"

Jean Lehmann: rnalehmann03@gmail.com ; jean.lehmann@universite-paris-saclay.fr

Correspondence may also be sent to Claire Toffano-Nioche: claire.toffano-nioche@i2bc.paris-saclay.fr

### Contents


**Supplementary Table 1.** DNA oligonucleotides used in this study.

**Supplementary Table 2.** Eukaryotic selection downloaded from NCBI.

**Supplementary Table 1**. Oligonucleotides used in this study to establish the efficiency of translation as a function of codon inserts following the start codon ATG. Quantification is made through the measurement of fluorescence of eGFP or mCherry fluorophores.

| **Sequence name** | **Sequence**<br>green: eGFP ; red: mCherry ; bold: T7 promoter ; underlined: additional sequence following the start codon. |
| --- | --- |
| eGFP | ATGGAGCTTTTCACTGGCGTTGTTCCCATCCTGGTCGAGCTGGACGGCGACG<br>TAAACGGCCACAAGTTCAGCGTGTCCGGCGAGGGCGAGGGCGATGCCACCT<br>ACGGCAAGCTGACCCTGAAGTTCATCTGCACCACCGGCAAGCTGCCCGTGCC<br>CTGGCCCACCCTCGTGACCACCCTGACCTACGGCGTGCAGTGCTTCAGCCGC<br>TACCCCGACCACATGAAGCAGCACGACTTCTTCAAGTCCGCCATGCCCGAAG<br>GCTACGTCCAGGAGCGCACCATCTTCTTCAAGGACGACGGCAACTACAAGA<br>CCCGCGCCGAGGTGAAGTTCGAGGGCGACACCCTGGTGAACCGCATCGAGC<br>TGAAGGGCATCGACTTCAAGGAGGACGGCAACATCCTGGGGCACAAGCTGG<br>AGTACAACTACAACAGCCACAACGTCTATATCATGGCCGACAAGCAGAAGA<br>ACGGCATCAAGGTGAACTTCAAGATCCGCCACAACATCGAGGACGGCAGCG<br>TGCAGCTCGCCGACCACTACCAGCAGAACACCCCCATCGGCGACGGCCCCG<br>TGCTGCTGCCCGACAACCACTACCTGAGCACCCAGTCCGCCCTGAGCAAAGA<br>CCCCAACGAGAAGCGCGATCACATGGTCCTGCTGGAGTTCGTGACCGCCGCC<br>GGGATCTAA |
| mCherry | ATGGTGAGCAAGGGCGAAGAAGATAACATGGCCATCATCAAGGAGTTCATG<br>CGCTTCAAGGTGCACATGGAGGGCTCCGTGAACGGCCACGAGTTCGAGATC<br>GAGGGCGAGGGCGAGGGCCGCCCCTACGAGGGCACCCAGACCGCCAAGCTG<br>AAGGTGACCAAGGGTGGCCCCCTGCCCTTCGCCTGGGACATCCTGTCCCCTC<br>AGTTCATGTACGGCTCCAAGGCCTACGTGAAGCACCCCGCCGACATCCCCGA<br>CTACTTGAAGCTGTCCTTCCCCGAGGGCTTCAAGTGGGAGCGCGTGATGAAC<br>TTCGAGGACGGCGGCGTGGTGACCGTGACCCAGGACTCCTCCCTGCAGGAC<br>GGCGAGTTCATCTACAAGGTGAAGCTGCGCGGCACCAACTTCCCCTCCGACG<br>GCCCCGTAATGCAGAAGAAGACCATGGGCTGGGAGGCCTCCTCCGAGCGGA<br>TGTACCCCGAGGACGGCGCCCTGAAGGGCGAGATCAAGCAGAGGCTGAAGC<br>TGAAGGACGGCGGCCACTACGACGCTGAGGTCAAGACCACCTACAAGGCCA<br>AGAAGCCCGTGCAGCTGCCCGGCGCCTACAACGTCAACATCAAGTTGGACA<br>TCACCTCCCACAACGAGGACTACACCATCGTGGAACAGTACGAACGCGCCG<br>AGGGCCGCCACTCCACCGGCGGCATGGACGAGCTGTACAAGTAA |
| T7-eGFP (ctrl) | GATCGAGATCTCGATCCCGCGAAAT**TAATACGACTCACTATAGGG**AGACC<br>ACAACGGTTTCCCTCTAGAAATAATTTTGTTTAACTTTAAGAAGGAGAGGTA<br>CCAATGGAGCTTTTCACTGGCGTTGTTCCCATCCTGGTCGAGCTGGACGGCG<br>ACGTAAACGGCCACAAGTTCAGCGTGTCCGGCGAGGGCGAGGGCGATGCCA<br>CCTACGGCAAGCTGACCCTGAAGTTCATCTGCACCACCGGCAAGCTGCCCGT<br>GCCCTGGCCCACCCTCGTGACCACCCTGACCTACGGCGTGCAGTGCTTCAGC<br>CGCTACCCCGACCACATGAAGCAGCACGACTTCTTCAAGTCCGCCATGCCCG<br>AAGGCTACGTCCAGGAGCGCACCATCTTCTTCAAGGACGACGGCAACTACA<br>AGACCCGCGCCGAGGTGAAGTTCGAGGGCGACACCCTGGTGAACCGCATCG<br>AGCTGAAGGGCATCGACTTCAAGGAGGACGGCAACATCCTGGGGCACAAGC<br>TGGAGTACAACTACAACAGCCACAACGTCTATATCATGGCCGACAAGCAGA |

| | |
|---|---|
| | AGAACGGCATCAAGGTGAACTTCAAGATCCGCCACAACATCGAGGACGGCA<br>GCGTGCAGCTCGCCGACCACTACCAGCAGAACACCCCCATCGGCGACGGCC<br>CCGTGCTGCTGCCCGACAACCACTACCTGAGCACCCAGTCCGCCCTGAGCAA<br>AGACCCCAACGAGAAGCGCGATCACATGGTCCTGCTGGAGTTCGTGACCGC<br>CGCCGGGATCTAACTCGAGCAAAGCCCGCCGAAAGGCGGGCTTTTCTGTGTC<br>GAC |
| T7-str1-eGFP | GATCGAGATCTCGATCCCGCGAAAT**TAATACGACTCACTATAGGG**AGACC<br>ACAACGGTTTCCCTCTAGAAATAATTTTGTTTAACTTTAAGAAGGAGAGGTA<br>CCAATGAAAAAATATTACGAGCTTTTCACTGGCGTTGTTCCCATCCTGGTCG<br>AGCTGGACGGCGACGTAAACGGCCACAAGTTCAGCGTGTCCGGCGAGGGCG<br>AGGGCGATGCCACCTACGGCAAGCTGACCCTGAAGTTCATCTGCACCACCG<br>GCAAGCTGCCCGTGCCCTGGCCCACCCTCGTGACCACCCTGACCTACGGCGT<br>GCAGTGCTTCAGCCGCTACCCCGACCACATGAAGCAGCACGACTTCTTCAAG<br>TCCGCCATGCCCGAAGGCTACGTCCAGGAGCGCACCATCTTCTTCAAGGACG<br>ACGGCAACTACAAGACCCGCGCCGAGGTGAAGTTCGAGGGCGACACCCTGG<br>TGAACCGCATCGAGCTGAAGGGCATCGACTTCAAGGAGGACGGCAACATCC<br>TGGGGCACAAGCTGGAGTACAACTACAACAGCCACAACGTCTATATCATGG<br>CCGACAAGCAGAAGAACGGCATCAAGGTGAACTTCAAGATCCGCCACAACA<br>TCGAGGACGGCAGCGTGCAGCTCGCCGACCACTACCAGCAGAACACCCCCA<br>TCGGCGACGGCCCCGTGCTGCTGCCCGACAACCACTACCTGAGCACCCAGTC<br>CGCCCTGAGCAAAGACCCCAACGAGAAGCGCGATCACATGGTCCTGCTGGA<br>GTTCGTGACCGCCGCCGGGATCTAACTCGAGCAAAGCCCGCCGAAAGGCGG<br>GCTTTTCTGTGTCGAC |
| T7-str2-eGFP | GATCGAGATCTCGATCCCGCGAAAT**TAATACGACTCACTATAGGG**AGACC<br>ACAACGGTTTCCCTCTAGAAATAATTTTGTTTAACTTTAAGAAGGAGAGGTA<br>CCAATGAAAAAAAATTACGAGCTTTTCACTGGCGTTGTTCCCATCCTGGTCG<br>AGCTGGACGGCGACGTAAACGGCCACAAGTTCAGCGTGTCCGGCGAGGGCG<br>AGGGCGATGCCACCTACGGCAAGCTGACCCTGAAGTTCATCTGCACCACCG<br>GCAAGCTGCCCGTGCCCTGGCCCACCCTCGTGACCACCCTGACCTACGGCGT<br>GCAGTGCTTCAGCCGCTACCCCGACCACATGAAGCAGCACGACTTCTTCAAG<br>TCCGCCATGCCCGAAGGCTACGTCCAGGAGCGCACCATCTTCTTCAAGGACG<br>ACGGCAACTACAAGACCCGCGCCGAGGTGAAGTTCGAGGGCGACACCCTGG<br>TGAACCGCATCGAGCTGAAGGGCATCGACTTCAAGGAGGACGGCAACATCC<br>TGGGGCACAAGCTGGAGTACAACTACAACAGCCACAACGTCTATATCATGG<br>CCGACAAGCAGAAGAACGGCATCAAGGTGAACTTCAAGATCCGCCACAACA<br>TCGAGGACGGCAGCGTGCAGCTCGCCGACCACTACCAGCAGAACACCCCCA<br>TCGGCGACGGCCCCGTGCTGCTGCCCGACAACCACTACCTGAGCACCCAGTC<br>CGCCCTGAGCAAAGACCCCAACGAGAAGCGCGATCACATGGTCCTGCTGGA<br>GTTCGTGACCGCCGCCGGGATCTAACTCGAGCAAAGCCCGCCGAAAGGCGG<br>GCTTTTCTGTGTCGAC |
| T7-str3-eGFP | GATCGAGATCTCGATCCCGCGAAAT**TAATACGACTCACTATAGGG**AGACC<br>ACAACGGTTTCCCTCTAGAAATAATTTTGTTTAACTTTAAGAAGGAGAGGTA<br>CCAATGAAAAAATATAACGAGCTTTTCACTGGCGTTGTTCCCATCCTGGTCG<br>AGCTGGACGGCGACGTAAACGGCCACAAGTTCAGCGTGTCCGGCGAGGGCG<br>AGGGCGATGCCACCTACGGCAAGCTGACCCTGAAGTTCATCTGCACCACCG<br>GCAAGCTGCCCGTGCCCTGGCCCACCCTCGTGACCACCCTGACCTACGGCGT<br>GCAGTGCTTCAGCCGCTACCCCGACCACATGAAGCAGCACGACTTCTTCAAG |

| | |
| --- | --- |
| | TCCGCCATGCCCGAAGGCTACGTCCAGGAGCGCACCATCTTCTTCAAGGACG<br>ACGGCAACTACAAGACCCGCGCCGAGGTGAAGTTCGAGGGCGACACCCTGG<br>TGAACCGCATCGAGCTGAAGGGCATCGACTTCAAGGAGGACGGCAACATCC<br>TGGGGCACAAGCTGGAGTACAACTACAACAGCCACAACGTCTATATCATGG<br>CCGACAAGCAGAAGAACGGCATCAAGGTGAACTTCAAGATCCGCCACAACA<br>TCGAGGACGGCAGCGTGCAGCTCGCCGACCACTACCAGCAGAACACCCCCA<br>TCGGCGACGGCCCCGTGCTGCTGCCCGACAACCACTACCTGAGCACCCAGTC<br>CGCCCTGAGCAAAGACCCCAACGAGAAGCGCGATCACATGGTCCTGCTGGA<br>GTTCGTGACCGCCGCCGGGATCTAACTCGAGCAAAGCCCGCCGAAAGGCGG<br>GCTTTTCTGTGTCGAC |
| T7-wk1-eGFP | GATCGAGATCTCGATCCCGCGAAAT**TAATACGACTCACTATAGGG**AGACC<br>ACAACGGTTTCCCTCTAGAAATAATTTTGTTTAACTTTAAGAAGGAGAGGTA<br>CCAATGTGGCCCGCCCCCGAGCTTTTCACTGGCGTTGTTCCCATCCTGGTCGA<br>GCTGGACGGCGACGTAAACGGCCACAAGTTCAGCGTGTCCGGCGAGGGCGA<br>GGGCGATGCCACCTACGGCAAGCTGACCCTGAAGTTCATCTGCACCACCGGC<br>AAGCTGCCCGTGCCCTGGCCCACCCTCGTGACCACCCTGACCTACGGCGTGC<br>AGTGCTTCAGCCGCTACCCCGACCACATGAAGCAGCACGACTTCTTCAAGTC<br>CGCCATGCCCGAAGGCTACGTCCAGGAGCGCACCATCTTCTTCAAGGACGAC<br>GGCAACTACAAGACCCGCGCCGAGGTGAAGTTCGAGGGCGACACCCTGGTG<br>AACCGCATCGAGCTGAAGGGCATCGACTTCAAGGAGGACGGCAACATCCTG<br>GGGCACAAGCTGGAGTACAACTACAACAGCCACAACGTCTATATCATGGCC<br>GACAAGCAGAAGAACGGCATCAAGGTGAACTTCAAGATCCGCCACAACATC<br>GAGGACGGCAGCGTGCAGCTCGCCGACCACTACCAGCAGAACACCCCCATC<br>GGCGACGGCCCCGTGCTGCTGCCCGACAACCACTACCTGAGCACCCAGTCCG<br>CCCTGAGCAAAGACCCCAACGAGAAGCGCGATCACATGGTCCTGCTGGAGT<br>TCGTGACCGCCGCCGGGATCTAACTCGAGCAAAGCCCGCCGAAAGGCGGGC<br>TTTTCTGTGTCGAC |
| T7-wk2-eGFP | GATCGAGATCTCGATCCCGCGAAAT**TAATACGACTCACTATAGGG**AGACC<br>ACAACGGTTTCCCTCTAGAAATAATTTTGTTTAACTTTAAGAAGGAGAGGTA<br>CCAATGTGGGGTGGTGGTGAGCTTTTCACTGGCGTTGTTCCCATCCTGGTCG<br>AGCTGGACGGCGACGTAAACGGCCACAAGTTCAGCGTGTCCGGCGAGGGCG<br>AGGGCGATGCCACCTACGGCAAGCTGACCCTGAAGTTCATCTGCACCACCG<br>GCAAGCTGCCCGTGCCCTGGCCCACCCTCGTGACCACCCTGACCTACGGCGT<br>GCAGTGCTTCAGCCGCTACCCCGACCACATGAAGCAGCACGACTTCTTCAAG<br>TCCGCCATGCCCGAAGGCTACGTCCAGGAGCGCACCATCTTCTTCAAGGACG<br>ACGGCAACTACAAGACCCGCGCCGAGGTGAAGTTCGAGGGCGACACCCTGG<br>TGAACCGCATCGAGCTGAAGGGCATCGACTTCAAGGAGGACGGCAACATCC<br>TGGGGCACAAGCTGGAGTACAACTACAACAGCCACAACGTCTATATCATGG<br>CCGACAAGCAGAAGAACGGCATCAAGGTGAACTTCAAGATCCGCCACAACA<br>TCGAGGACGGCAGCGTGCAGCTCGCCGACCACTACCAGCAGAACACCCCCA<br>TCGGCGACGGCCCCGTGCTGCTGCCCGACAACCACTACCTGAGCACCCAGTC<br>CGCCCTGAGCAAAGACCCCAACGAGAAGCGCGATCACATGGTCCTGCTGGA<br>GTTCGTGACCGCCGCCGGGATCTAACTCGAGCAAAGCCCGCCGAAAGGCGG<br>GCTTTTCTGTGTCGAC |
| T7-wk3-eGFP | GATCGAGATCTCGATCCCGCGAAAT**TAATACGACTCACTATAGGG**AGACC<br>ACAACGGTTTCCCTCTAGAAATAATTTTGTTTAACTTTAAGAAGGAGAGGTA<br>CCAATGTGGCCCTGGGGGGAGCTTTTCACTGGCGTTGTTCCCATCCTGGTCG |

| | |
| --- | --- |
| | AGCTGGACGGCGACGTAAACGGCCACAAGTTCAGCGTGTCCGGCGAGGGCGAGGGCGATGCCACCTACGGCAAGCTGACCCTGAAGTTCATCTGCACCACCGGCAAGCTGCCCGTGCCCTGGCCCACCCTCGTGACCACCCTGACCTACGGCGTGCAGTGCTTCAGCCGCTACCCCGACCACATGAAGCAGCACGACTTCTTCAAGTCCGCCATGCCCGAAGGCTACGTCCAGGAGCGCACCATCTTCTTCAAGGACGACGGCAACTACAAGACCCGCGCCGAGGTGAAGTTCGAGGGCGACACCCTGGTGAACCGCATCGAGCTGAAGGGCATCGACTTCAAGGAGGACGGCAACATCCTGGGGCACAAGCTGGAGTACAACTACAACAGCCACAACGTCTATATCATGGCCGACAAGCAGAAGAACGGCATCAAGGTGAACTTCAAGATCCGCCACAACATCGAGGACGGCAGCGTGCAGCTCGCCGACCACTACCAGCAGAACACCCCCATCGGCGACGGCCCCGTGCTGCTGCCCGACAACCACTACCTGAGCACCCAGTCCGCCCTGAGCAAAGACCCCAACGAGAAGCGCGATCACATGGTCCTGCTGGAGTTCGTGACCGCCGCCGGGATCTAACTCGAGCAAAGCCCGCCGAAAGGCGGGCTTTTCTGTGTCGAC |
| T7-mCherry (ctrl) | GATCGAGATCTCGATCCCGCGAAAT**TAATACGACTCACTATAGGG**AGACCACAACGGTTTCCCTCTAGAAATAATTTTGTTTAACTTTAAGAAGGAGAGGTACCAATGGTGAGCAAGGGCGAAGAAGATAACATGGCCATCATCAAGGAGTTCATGCGCTTCAAGGTGCACATGGAGGGCTCCGTGAACGGCCACGAGTTCGAGATCGAGGGCGAGGGCGAGGGCCGCCCCTACGAGGGCACCCAGACCGCCAAGCTGAAGGTGACCAAGGGTGGCCCCCTGCCCTTCGCCTGGGACATCCTGTCCCCTCAGTTCATGTACGGCTCCAAGGCCTACGTGAAGCACCCCGCCGACATCCCCGACTACTTGAAGCTGTCCTTCCCCGAGGGCTTCAAGTGGGAGCGCGTGATGAACTTCGAGGACGGCGGCGTGGTGACCGTGACCCAGGACTCCTCCCTGCAGGACGGCGAGTTCATCTACAAGGTGAAGCTGCGCGGCACCAACTTCCCCTCCGACGGCCCCGTAATGCAGAAGAAGACCATGGGCTGGGAGGCCTCCTCCGAGCGGATGTACCCCGAGGACGGCGCCCTGAAGGGCGAGATCAAGCAGAGGCTGAAGCTGAAGGACGGCGGCCACTACGACGCTGAGGTCAAGACCACCTACAAGGCCAAGAAGCCCGTGCAGCTGCCCGGCGCCTACAACGTCAACATCAAGTTGGACATCACCTCCCACAACGAGGACTACACCATCGTGGAACAGTACGAACGCGCCGAGGGCCGCCACTCCACCGGCGGCATGGACGAGCTGTACAAGTAACTCGAGCAAAGCCCGCCGAAAGGCGGGCTTTTCTGTGTCGAC |
| T7-str1-mCherry | GATCGAGATCTCGATCCCGCGAAAT**TAATACGACTCACTATAGGG**AGACCACAACGGTTTCCCTCTAGAAATAATTTTGTTTAACTTTAAGAAGGAGAGGTACCAATGAAAAAATATTACGTGAGCAAGGGCGAAGAAGATAACATGGCCATCATCAAGGAGTTCATGCGCTTCAAGGTGCACATGGAGGGCTCCGTGAACGGCCACGAGTTCGAGATCGAGGGCGAGGGCGAGGGCCGCCCCTACGAGGGCACCCAGACCGCCAAGCTGAAGGTGACCAAGGGTGGCCCCCTGCCCTTCGCCTGGGACATCCTGTCCCCTCAGTTCATGTACGGCTCCAAGGCCTACGTGAAGCACCCCGCCGACATCCCCGACTACTTGAAGCTGTCCTTCCCCGAGGGCTTCAAGTGGGAGCGCGTGATGAACTTCGAGGACGGCGGCGTGGTGACCGTGACCCAGGACTCCTCCCTGCAGGACGGCGAGTTCATCTACAAGGTGAAGCTGCGCGGCACCAACTTCCCCTCCGACGGCCCCGTAATGCAGAAGAAGACCATGGGCTGGGAGGCCTCCTCCGAGCGGATGTACCCCGAGGACGGCGCCCTGAAGGGCGAGATCAAGCAGAGGCTGAAGCTGAAGGACGGCGGCCACTACGACGCTGAGGTCAAGACCACCTACAAGGCCAAGAAGCCCGTGCAGCTGCCCGGCGCCTACAACGTCAACATCAAGTTGGACATCACCTCCCACAACGAGGACTACACCATCGTGGAACAGTACGAACGCGCCGAGGGCCGCCACTCCACCGGCGGCATGGACGAGCTGTACAAGTAACTCGAGCAAAGCCCGCCGAAAGGCGGGCTTTTCTGTGTCGAC |

| | |
| --- | --- |
| T7-str2-mCherry | GATCGAGATCTCGATCCCGCGAAAT**TAATACGACTCACTATAGGG**AGACC<br>ACAACGGTTTCCCTCTAGAAATAATTTTGTTTAACTTTAAGAAGGAGAGGTA<br>CCAATG<u>AAAAAAAATTAC</u>GTGAGCAAGGGCGAAGAAGATAACATGGCCATC<br>ATCAAGGAGTTCATGCGCTTCAAGGTGCACATGGAGGGCTCCGTGAACGGC<br>CACGAGTTCGAGATCGAGGGCGAGGGCGAGGGCCGCCCCTACGAGGGCACC<br>CAGACCGCCAAGCTGAAGGTGACCAAGGGTGGCCCCCTGCCCTTCGCCTGG<br>GACATCCTGTCCCCTCAGTTCATGTACGGCTCCAAGGCCTACGTGAAGCACC<br>CCGCCGACATCCCCGACTACTTGAAGCTGTCCTTCCCCGAGGGCTTCAAGTG<br>GGAGCGCGTGATGAACTTCGAGGACGGCGGCGTGGTGACCGTGACCCAGGA<br>CTCCTCCCTGCAGGACGGCGAGTTCATCTACAAGGTGAAGCTGCGCGGCACC<br>AACTTCCCCTCCGACGGCCCCGTAATGCAGAAGAAGACCATGGGCTGGGAG<br>GCCTCCTCCGAGCGGATGTACCCCGAGGACGGCGCCCTGAAGGGCGAGATC<br>AAGCAGAGGCTGAAGCTGAAGGACGGCGGCCACTACGACGCTGAGGTCAAG<br>ACCACCTACAAGGCCAAGAAGCCCGTGCAGCTGCCCGGCGCCTACAACGTC<br>AACATCAAGTTGGACATCACCTCCCACAACGAGGACTACACCATCGTGGAA<br>CAGTACGAACGCGCCGAGGGCCGCCACTCCACCGGCGGCATGGACGAGCTG<br>TACAAGTAACTCGAGCAAAGCCCGCCGAAAGGCGGGCTTTTCTGTGTCGAC |
| T7-str3-mCherry | GATCGAGATCTCGATCCCGCGAAAT**TAATACGACTCACTATAGGG**AGACC<br>ACAACGGTTTCCCTCTAGAAATAATTTTGTTTAACTTTAAGAAGGAGAGGTA<br>CCAATG<u>AAAAAATATAAC</u>GTGAGCAAGGGCGAAGAAGATAACATGGCCATC<br>ATCAAGGAGTTCATGCGCTTCAAGGTGCACATGGAGGGCTCCGTGAACGGC<br>CACGAGTTCGAGATCGAGGGCGAGGGCGAGGGCCGCCCCTACGAGGGCACC<br>CAGACCGCCAAGCTGAAGGTGACCAAGGGTGGCCCCCTGCCCTTCGCCTGG<br>GACATCCTGTCCCCTCAGTTCATGTACGGCTCCAAGGCCTACGTGAAGCACC<br>CCGCCGACATCCCCGACTACTTGAAGCTGTCCTTCCCCGAGGGCTTCAAGTG<br>GGAGCGCGTGATGAACTTCGAGGACGGCGGCGTGGTGACCGTGACCCAGGA<br>CTCCTCCCTGCAGGACGGCGAGTTCATCTACAAGGTGAAGCTGCGCGGCACC<br>AACTTCCCCTCCGACGGCCCCGTAATGCAGAAGAAGACCATGGGCTGGGAG<br>GCCTCCTCCGAGCGGATGTACCCCGAGGACGGCGCCCTGAAGGGCGAGATC<br>AAGCAGAGGCTGAAGCTGAAGGACGGCGGCCACTACGACGCTGAGGTCAAG<br>ACCACCTACAAGGCCAAGAAGCCCGTGCAGCTGCCCGGCGCCTACAACGTC<br>AACATCAAGTTGGACATCACCTCCCACAACGAGGACTACACCATCGTGGAA<br>CAGTACGAACGCGCCGAGGGCCGCCACTCCACCGGCGGCATGGACGAGCTG<br>TACAAGTAACTCGAGCAAAGCCCGCCGAAAGGCGGGCTTTTCTGTGTCGAC |
| T7-wk1-mCherry | GATCGAGATCTCGATCCCGCGAAAT**TAATACGACTCACTATAGGG**AGACC<br>ACAACGGTTTCCCTCTAGAAATAATTTTGTTTAACTTTAAGAAGGAGAGGTA<br>CCAATG<u>TGGCCCGCCCCC</u>GTGAGCAAGGGCGAAGAAGATAACATGGCCATC<br>ATCAAGGAGTTCATGCGCTTCAAGGTGCACATGGAGGGCTCCGTGAACGGC<br>CACGAGTTCGAGATCGAGGGCGAGGGCGAGGGCCGCCCCTACGAGGGCACC<br>CAGACCGCCAAGCTGAAGGTGACCAAGGGTGGCCCCCTGCCCTTCGCCTGG<br>GACATCCTGTCCCCTCAGTTCATGTACGGCTCCAAGGCCTACGTGAAGCACC<br>CCGCCGACATCCCCGACTACTTGAAGCTGTCCTTCCCCGAGGGCTTCAAGTG<br>GGAGCGCGTGATGAACTTCGAGGACGGCGGCGTGGTGACCGTGACCCAGGA<br>CTCCTCCCTGCAGGACGGCGAGTTCATCTACAAGGTGAAGCTGCGCGGCACC<br>AACTTCCCCTCCGACGGCCCCGTAATGCAGAAGAAGACCATGGGCTGGGAG<br>GCCTCCTCCGAGCGGATGTACCCCGAGGACGGCGCCCTGAAGGGCGAGATC<br>AAGCAGAGGCTGAAGCTGAAGGACGGCGGCCACTACGACGCTGAGGTCAAG<br>ACCACCTACAAGGCCAAGAAGCCCGTGCAGCTGCCCGGCGCCTACAACGTC |

| | |
|---|---|
| | AACATCAAGTTGGACATCACCTCCCACAACGAGGACTACACCATCGTGGAA<br>CAGTACGAACGCGCCGAGGGCCGCCACTCCACCGGCGGCATGGACGAGCTG<br>TACAAGTAACTCGAGCAAAGCCCGCCGAAAGGCGGGCTTTTCTGTGTCGAC |
| T7-wk2-mCherry | GATCGAGATCTCGATCCCGCGAAAT**TAATACGACTCACTATAGGG**AGACC<br>ACAACGGTTTCCCTCTAGAAATAATTTTGTTTAACTTTAAGAAGGAGAGGTA<br>CCAATGTGGGGTGGTGGTGTGAGCAAGGGCGAAGAAGATAACATGGCCATC<br>ATCAAGGAGTTCATGCGCTTCAAGGTGCACATGGAGGGCTCCGTGAACGGC<br>CACGAGTTCGAGATCGAGGGCGAGGGCGAGGGCCGCCCCTACGAGGGCACC<br>CAGACCGCCAAGCTGAAGGTGACCAAGGGTGGCCCCCTGCCCTTCGCCTGG<br>GACATCCTGTCCCCTCAGTTCATGTACGGCTCCAAGGCCTACGTGAAGCACC<br>CCGCCGACATCCCCGACTACTTGAAGCTGTCCTTCCCCGAGGGCTTCAAGTG<br>GGAGCGCGTGATGAACTTCGAGGACGGCGGCGTGGTGACCGTGACCCAGGA<br>CTCCTCCCTGCAGGACGGCGAGTTCATCTACAAGGTGAAGCTGCGCGGCACC<br>AACTTCCCCTCCGACGGCCCCGTAATGCAGAAGAAGACCATGGGCTGGGAG<br>GCCTCCTCCGAGCGGATGTACCCCGAGGACGGCGCCCTGAAGGGCGAGATC<br>AAGCAGAGGCTGAAGCTGAAGGACGGCGGCCACTACGACGCTGAGGTCAAG<br>ACCACCTACAAGGCCAAGAAGCCCGTGCAGCTGCCCGGCGCCTACAACGTC<br>AACATCAAGTTGGACATCACCTCCCACAACGAGGACTACACCATCGTGGAA<br>CAGTACGAACGCGCCGAGGGCCGCCACTCCACCGGCGGCATGGACGAGCTG<br>TACAAGTAACTCGAGCAAAGCCCGCCGAAAGGCGGGCTTTTCTGTGTCGAC |
| T7-wk3-mCherry | GATCGAGATCTCGATCCCGCGAAAT**TAATACGACTCACTATAGGG**AGACC<br>ACAACGGTTTCCCTCTAGAAATAATTTTGTTTAACTTTAAGAAGGAGAGGTA<br>CCAATGTGGCCCTGGGGGGTGAGCAAGGGCGAAGAAGATAACATGGCCATC<br>ATCAAGGAGTTCATGCGCTTCAAGGTGCACATGGAGGGCTCCGTGAACGGC<br>CACGAGTTCGAGATCGAGGGCGAGGGCGAGGGCCGCCCCTACGAGGGCACC<br>CAGACCGCCAAGCTGAAGGTGACCAAGGGTGGCCCCCTGCCCTTCGCCTGG<br>GACATCCTGTCCCCTCAGTTCATGTACGGCTCCAAGGCCTACGTGAAGCACC<br>CCGCCGACATCCCCGACTACTTGAAGCTGTCCTTCCCCGAGGGCTTCAAGTG<br>GGAGCGCGTGATGAACTTCGAGGACGGCGGCGTGGTGACCGTGACCCAGGA<br>CTCCTCCCTGCAGGACGGCGAGTTCATCTACAAGGTGAAGCTGCGCGGCACC<br>AACTTCCCCTCCGACGGCCCCGTAATGCAGAAGAAGACCATGGGCTGGGAG<br>GCCTCCTCCGAGCGGATGTACCCCGAGGACGGCGCCCTGAAGGGCGAGATC<br>AAGCAGAGGCTGAAGCTGAAGGACGGCGGCCACTACGACGCTGAGGTCAAG<br>ACCACCTACAAGGCCAAGAAGCCCGTGCAGCTGCCCGGCGCCTACAACGTC<br>AACATCAAGTTGGACATCACCTCCCACAACGAGGACTACACCATCGTGGAA<br>CAGTACGAACGCGCCGAGGGCCGCCACTCCACCGGCGGCATGGACGAGCTG<br>TACAAGTAACTCGAGCAAAGCCCGCCGAAAGGCGGGCTTTTCTGTGTCGAC |

**Supplementary Table 2.** Eukaryotic selection downloaded from the NCBI assembly to establish the plots of **Figure 4C**.

| | | |
| --- | --- | --- |
| Arabidopsis thaliana TAIR10 | thale cress | GCA_000001735.2_TAIR10.1 |
| Caenorhabditis elegans cel235 | worm | GCA_000002985.3_WBcel235 |
| Chlamydomonas reinhardtii v5.5 | green algae | GCA_000002595.3_Chlamydomonas_reinhardtii_v5.5 |
| Danio rerio GRCz11 | zebrafish | GCF_000002035.6_GRCz11 |
| Drosophila melanogaster 6 | fruit fly | GCA_000001215.4_Release_6_plus_ISO1_MT |
| Homo sapiens GRCh38.p14 | human | GCF_000001405.40_GRCh38.p14 |
| Mus musculus GRCm39 | house mouse | GCF_000001635.27_GRCm39 |
| Saccharomyces cerevisiae S288C | baker's yeast | GCA_000146045.2_R64SacCer |
| Schizosaccharomyces pombe ASM294v2 | fission yeast | GCA_000002945.2_ASM294v2_SchPom |
